# Cross-tissue FGF signaling coordinates the primary-to-secondary neural tube transition

**DOI:** 10.64898/2026.12.08.772151

**Authors:** Jian Xiong Wang, Marius Predel, Siew Zhuan Tan, Anneka Platts, Margaritis Voliotis, Melanie D. White

## Abstract

Cross-tissue signaling integrates cell behaviors with molecular and mechanical cues from neighboring tissues. The embryonic precursor to the brain and spinal cord, the neural tube, forms through distinct processes of primary and secondary neurulation that must be integrated at a junctional zone (JZ). How these different processes are coordinated to establish neural tube continuity is unresolved. Using quantitative live imaging and tissue-specific perturbations in quail embryos, we reveal JZ convergent thickening is the tissue-scale driver of the primary-to-secondary transition. This process depends on FGF signaling in both the JZ and non-neural ectoderm (NNE). In the JZ, FGF-SLUG signaling promotes cell ingression. In the NNE, FGF restrains SMAD2/3-dependent TGFβ activity, limiting *FN1* transcription and fibronectin deposition. This maintains an extracellular environment permissive for ingression in the neighboring JZ. FGF disruption impairs convergent thickening and neural tube continuity. Thus, cross-tissue FGF signaling coordinates three-dimensional morphogenesis through complementary cellular and extracellular mechanisms.

## INTRODUCTION

The formation of complex three-dimensional embryonic structures requires coordinated morphogenesis across neighboring tissues^1–3^. Epithelial morphogenesis is shaped not only by intrinsic cellular behaviors but also by molecular and mechanical cues from the surrounding tissue environment^2–6^. A key challenge is understanding how these inputs are integrated across tissues to coordinate the cellular behaviors that generate complex epithelial architectures.

Neural tube formation provides a compelling example of this challenge, transforming a relatively flat, two-dimensional neuroepithelial sheet, called the neural plate, into a three-dimensional tubular structure that gives rise to the brain and spinal cord^7,8^. In amniotes, this transformation proceeds along the anterior-posterior axis through two distinct morphogenetic processes^7^. The anterior neural tube forms through the bending and fusion of the neural plate to form a closed tube, in a process called primary neurulation^7,9^. By contrast, the posterior neural tube develops through condensation of cells to form a solid rod, followed by cavitation to establish a central lumen, in a process termed secondary neurulation^10^. Although the cellular and molecular mechanisms underlying primary and secondary neurulation have been extensively studied, how these distinct morphogenetic processes are coordinated to establish a continuous neural tube has received considerably less attention.

A transitional junctional zone, where primary neurulation gradually cedes to secondary neurulation, has been identified in avian^11,12^ and human^13,14^ embryos. Rather than representing simply an anatomical boundary between these two processes, the junctional zone is a specialized morphogenetic region in which they are actively integrated to establish neural tube continuity^15^.

In avian embryos, this integration occurs through a distinct morphogenetic process termed junctional neurulation^16^. In humans, disruption of junctional neurulation results in junctional neural tube defects (JNTDs), a form of spinal dysraphism characterized by a lack of structural and functional continuity between the primary and secondary neural tubes^17–20^. JNTDs are associated with lower limb deformities, impaired motor and sensory function, and incontinence^17^. Our recent work revealed two distinct cellular behaviors within the junctional zone that drive junctional neurulation^15^: lateral neuroepithelial cells converge medially, while medial neuroepithelial cells ingress into deeper ventral tissues. These coordinated behaviors indicate that the junctional zone is an actively remodeling morphogenetic interface, where neuroepithelial cells undergo extensive rearrangements along both the mediolateral and dorsoventral axes. How these cellular behaviors are coordinated to drive tissue-scale remodeling at the primary-to-secondary neurulation interface, however, remains to be established.

The extensive tissue remodeling that occurs within the junctional zone raises the question of how neuroepithelial behaviors are coordinated with signals from neighboring tissues. FGF signaling has emerged as an important mechanism for coordinating morphogenesis between neighboring tissues, regulating reciprocal epithelial–mesenchymal interactions, tissue growth and the cellular behaviors that drive tissue remodeling. For example, reciprocal epithelial–mesenchymal FGF9–FGF10 signaling coordinates cecal morphogenesis, with epithelial FGF9 promoting mesenchymal expansion and Fgf10 expression, while mesenchymal FGF10 stimulates epithelial budding^21^. During limb development, reciprocal signaling between mesenchymal FGF10 and ectodermal FGF8 coordinates limb bud initiation and outgrowth^22,23^. FGF signaling also regulates neural tube morphogenesis through cross-tissue interactions, with presomitic mesoderm-derived FGF3 modulating BMP signaling in the adjacent neuroepithelium to coordinate neural tube closure with axial extension^24^. Our previous work demonstrated that FGF–SLUG signaling promotes EMT in medial junctional zone cells, driving their ingression perpendicular to the epithelial plane^15^. This established a role for FGF signaling in junctional zone remodeling, but whether FGF coordinates morphogenesis through distinct functions in neighboring tissues has not been investigated. Although disruption of FGF signaling causes defects in posterior neural tube development^24–26^, how cross-tissue FGF signaling regulates three-dimensional remodeling of the junctional neural tube and coordinates the transition from primary to secondary neurulation remains unclear.

Here, using three-dimensional tissue reconstruction, quantitative live imaging and tissue-specific functional perturbations in quail embryos, we identify convergent thickening as a distinct tissue-scale transformation that shapes the junctional neural tube at the primary-to-secondary neurulation interface. Convergent thickening couples mediolateral convergence with dorsoventral thickening of the JZ and depends on cell ingression regulated by distinct but complementary functions of FGF signaling in neighboring tissues. While FGF signaling within the junctional zone promotes cell ingression through the previously identified FGF–SLUG axis, FGF signaling in the surrounding non-neural ectoderm (NNE) restricts fibronectin production, maintaining an extracellular environment permissive for ingression. Furthermore, disruption of FGF signaling impairs early convergent thickening and subsequently compromises neural tube continuity. Together, our findings reveal how FGF-dependent interactions between neighboring tissues coordinate three-dimensional morphogenesis to establish continuity between the primary and secondary neural tubes.

## RESULTS

### Convergent thickening drives three-dimensional morphogenesis of the junctional neural tube

The junctional neural tube originates from the junctional zone, a territory located posterior and lateral to Hensen’s node and anterior to the primitive streak, first emerging at the 5-somite stage (ss) in quail embryos^16^. Our previous work revealed that the junctional zone progressively narrows along the mediolateral (ML) axis from 5ss to 10ss when the posterior neuropore is concealed^15^. While these studies have demonstrated the two-dimensional remodeling of the junctional neural tube, how this specialized neural tube segment acquires its three-dimensional structure remains an open question.

To address this, we performed three-dimensional tissue reconstructions followed by quantitative morphometric analyses of the junctional zone from 5ss to 10ss in quail embryos. Embryos fixed at 5ss and 10ss were immunostained for SOX2 and E-cadherin to delineate the neural plate and the surrounding non-neural ectoderm (NNE)^16^, respectively, thereby precisely defining the boundaries of the junctional zone (Fig. 1a,b). In parallel, embryos were counterstained with DAPI to visualize nuclei and imaged with two-photon excitation microscopy to capture the full dorsoventral (DV) thickness of the junctional zone. We then segmented the contour of the junctional zone to generate three-dimensional reconstructions and enable quantitative analysis of tissue architecture (Fig. 1c,d).

**Fig. 1.**
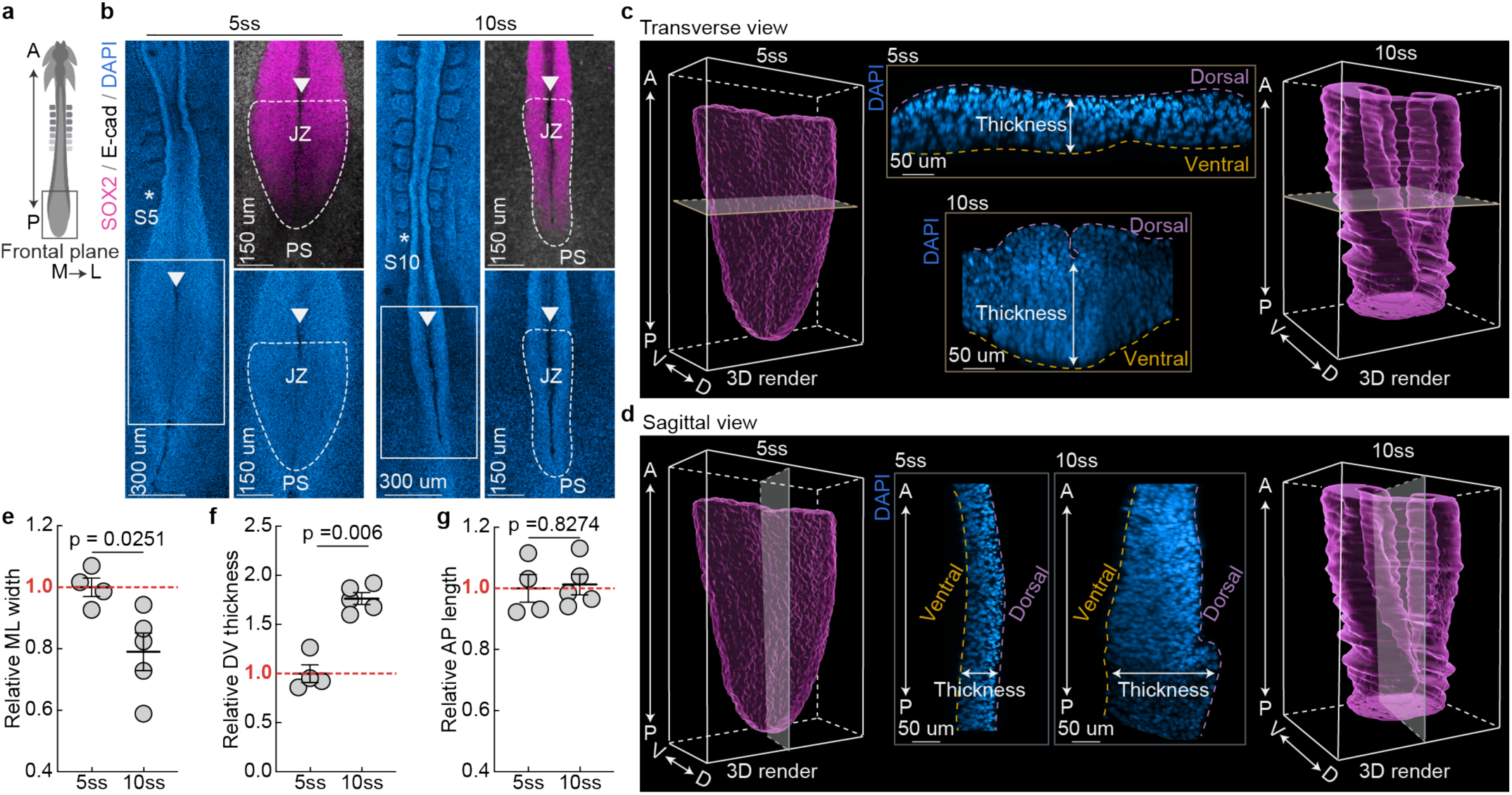
Convergent thickening drives three-dimensional morphogenesis of the junctional neural tube. **a,** Schematic illustrating the frontal view of the junctional zone (JZ) in a quail embryo. **b,** Representative frontal views of quail embryos at 5ss and 10ss, showing SOX2 immunofluorescence (magenta), E-cadherin (greyscale) and DAPI-labelled nuclei (blue). Dashed white outlines delineate the JZ. White arrowheads indicate Hensen’s node. PS, primitive streak. **c,d,** Three-dimensional reconstructions of the JZ at 5ss and 10ss, with corresponding transverse (**c**) and sagittal (**d**) optical sections showing DAPI-labelled nuclei. Magenta renderings represent the reconstructed JZ. Grey planes indicate the positions of the transverse and sagittal sections. Dashed lines delineate the dorsal (purple) and ventral (yellow) tissue surfaces, and double-headed arrows indicate dorsoventral (DV) thickness. **e–g,** Quantification of the mediolateral (ML) width (**e**), DV thickness (**f**) and anteroposterior (AP) length (**g**) of the JZ at 5ss and 10ss. Measurements are normalised to the mean values at 5ss (red dashed lines, 1.0). Each dot represents one embryo (n = 4 embryos at 5ss and n = 5 embryos at 10ss). Data are presented as mean ± s.e.m. Two-tailed unpaired t-test. Scale bars, 300 μm (frontal overviews), 150 μm (enlarged frontal views) and 50 μm (transverse and sagittal sections).

At 5ss, the junctional zone displayed a relatively flat and thin morphology (Fig. 1c,d). By 10ss, the tissue had undergone substantial three-dimensional remodeling, characterized by a 21.01% ± 6.10% (mean ± s.e.m.) reduction in the ML width, and a concomitant 76.40% ± 5.96% increase in the DV thickness (Fig. 1e,f). Notably, the reduction in ML width was not accompanied by anteroposterior (AP) elongation (Fig. 1g). This absence of the coordinated narrowing and perpendicular elongation characteristic of convergent extension indicates that this process does not account for the observed tissue-scale remodelling^27^. Instead, the reduction in ML width is accompanied by a pronounced increase in DV thickness, consistent with a distinct three-dimensional morphogenetic process called *convergent thickening*^28,29^. In contrast, the primary neural tube showed no significant change in thickness between 5ss and 10ss (Supplementary Fig. 1). To our knowledge, this is the first description of convergent thickening in the avian embryo. Together, these findings identify convergent thickening as a three-dimensional morphogenetic process that remodels the junctional neural tube.

### Convergent thickening is mediated by FGF-dependent cell ingression

To elucidate the cellular mechanisms underlying convergent thickening, we first assessed whether changes in cell number or proliferation could account for this tissue-scale transformation. Embryos were fixed at 5ss or 10ss and stained with DAPI to visualize nuclei (Fig. 2a–c) and immunostained for phospho-histone H3 (pHH3) to identify mitotic cells^30^ (Fig. 2d–f). Both the total number of junctional zone cells and the percentage of pHH3-positive cells were comparable between the two stages (Fig. 2c,f), suggesting that neither an increase in cell number nor elevated cell proliferation could account for the observed convergent thickening.

**Fig. 2.**
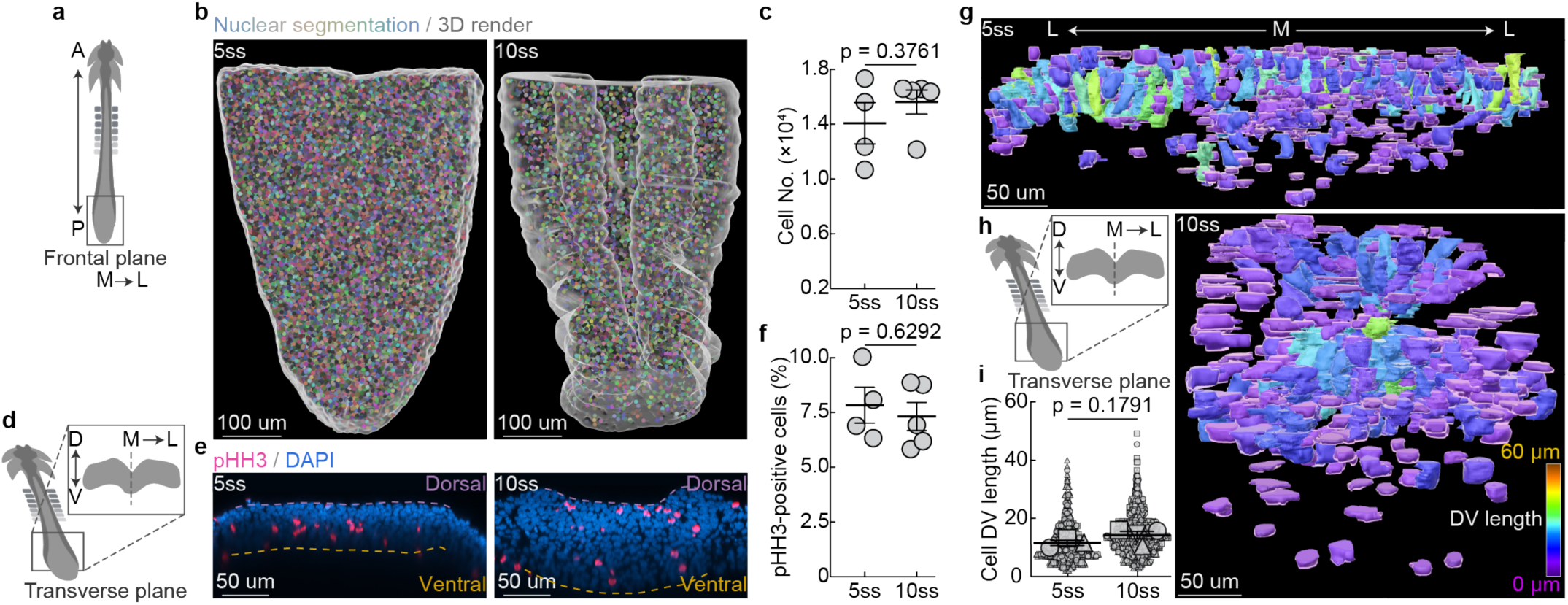
Convergent thickening occurs without detectable changes in cell number or dorsoventral cell length. **a,** Schematic illustrating the frontal view of the junctional zone (JZ) in a quail embryo. **b,** Representative three-dimensional visualizations of nuclei in the JZ at 5ss and 10ss. Each color-coded spot represents an individual nucleus within the reconstructed JZ surface (grey). **c,** Quantification of the total number of JZ cells at 5ss and 10ss. **d,** Schematic illustrating the transverse view of the JZ. **e,** Representative transverse sections of the JZ at 5ss and 10ss, showing phospho-histone H3 (pHH3) immunofluorescence (magenta) and DAPI-labelled nuclei (blue). Dashed lines delineate the dorsal (purple) and ventral (yellow) tissue surfaces. **f,** Quantification of the percentage of pHH3-positive cells within the JZ at 5ss and 10ss. **g,h,** Three-dimensional surface reconstructions of JZ cells labelled by electroporation with membrane-localized EGFP (memb-EGFP), followed by two-photon excitation imaging and cell-surface segmentation at 5ss (**g**) and 10ss (**h**). Reconstructed cell surfaces are color-coded according to their dorsoventral (DV) lengths (color scale, 0–60 μm). **i,** Quantification of the DV length of individual JZ cells at 5ss and 10ss. Each dot represents one embryo in **c,f** and one cell in i (for **c** and **f,** n = 4 embryos at 5ss and n = 5 embryos at 10ss; for **i,** n = 668 cells from 3 embryos at 5ss and n = 922 cells from 4 embryos at 10ss). Data are presented as mean ± s.e.m. Statistical comparisons were performed on embryo-level mean values using two-tailed unpaired t-test. Scale bars, 100 μm (**b**) and 50 μm (**e,g**).

We next assessed whether cell elongation could account for convergent thickening of the junctional zone as has been reported in other systems^29^. Embryos were electroporated with a membrane-localized EGFP (memb-EGFP) plasmid at 1ss and fixed at either 5ss or 10ss. The memb-EGFP signal was automatically segmented and reconstructed to generate three-dimensional cell surfaces (Fig. 2g,h and Supplementary Fig. 2). Quantitative morphometric comparison revealed no significant difference in DV cell length between these stages (Fig. 2i), indicating that cell elongation along the DV axis is also unlikely to account for the observed tissue transformation.

We therefore considered that cell rearrangement along the DV axis contributes to convergent thickening. In support of this hypothesis, our previous live imaging study identified collective ingression of medial junctional zone cells^15^. This process is characterized by progressive apical constriction, during which the apical area of medial cells gradually decreases until they disappear from the dorsal surface and ingress into deeper ventral tissue^15^. Our previous study further demonstrated that medial junctional zone cell ingression is powered by SLUG-dependent epithelial-to-mesenchymal transition (EMT)^15^. Importantly, both pharmacological and genetic inhibition of FGF signaling reduced SLUG expression and impaired cell ingression^15^. Based on these findings, we inhibited FGF signaling to investigate whether FGF-dependent cell ingression contributes to convergent thickening.

Specifically, we treated transgenic quail embryos expressing cytoplasmic Kaede or nuclear-localized mCherry and membrane-bound EGFP (nuc-mCherry-memb-EGFP)^31^ with 10 μM infigratinib^32^, an FGF receptor inhibitor, or DMSO as a control at 5ss. Embryos were subsequently imaged live for 2 – 4 hours, and tissue deformation mesh analysis^33–35^ was performed to quantify local tissue dynamics in control and FGF-inhibited embryos (Supplementary Fig. 3a). In control embryos, grid elements within the medial junctional zone exhibited progressive area contraction of 33.88% ± 7.58% (mean ± s.e.m.), consistent with the apical constriction and ingression of medial cells previously observed at the cellular level^15^. By contrast, FGF inhibition largely abolished this medial area contraction, with a reduction of only 1.01% ± 6.56% (Fig. 3a–e, Supplementary Fig. 3b and Supplementary Video 1), consistent with impaired medial cell ingression. We next examined whether impaired medial area contraction was accompanied by reduced tissue convergence. Quantitative analysis of grid deformation revealed that the ML width of grid elements progressively decreased by 23.53% ± 7.06% in control embryos, whereas it increased by 8.98% ± 5.15% following FGF inhibition (Fig. 3f–h, Supplementary Fig. 3c and Supplementary Video 1). These live-imaging results show that impaired FGF-dependent medial cell ingression occurs concomitantly with reduced tissue convergence.

**Fig. 3.**
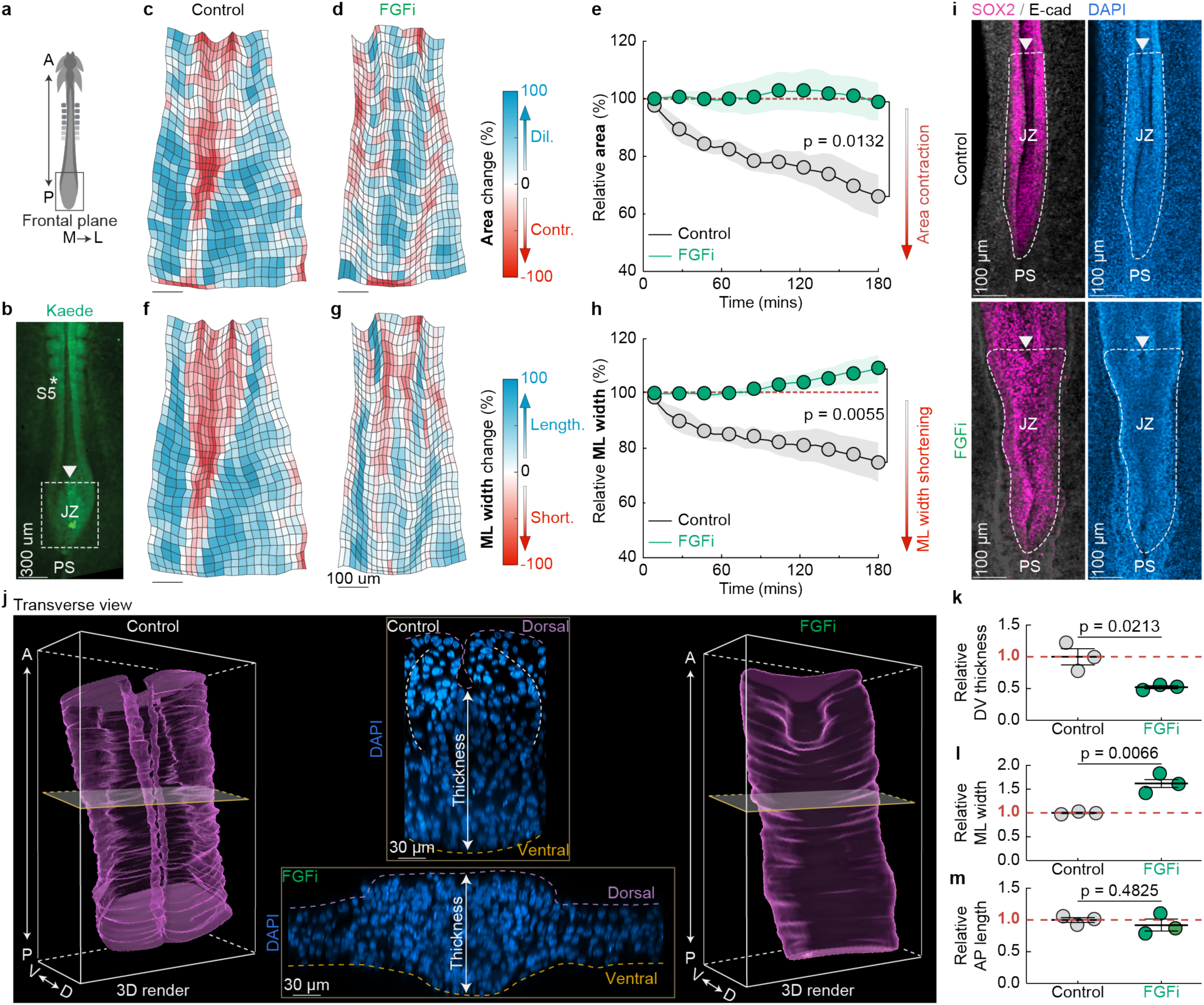
Convergent thickening requires FGF-dependent cell ingression. **a,** Schematic illustration of a quail embryo showing the frontal plane of the junctional zone. **b,** Frontal view of a 5ss Kaede-expressing quail embryo, showing the junctional zone (JZ; white dashed box) selected for tissue-deformation analysis. The white arrowhead indicates Hensen’s node. PS, primitive streak. **c,d,** Tissue-deformation meshes showing relative changes in mesh element area after 2 – 4 hours of live imaging in control (**c**) and FGF-inhibited (FGFi; **d**) embryos. Color coding indicates area contraction (Contr.; red), dilation (Dil.; blue) and no change (white) relative to the initial time point. **e,** Quantification of relative mesh area over 180 min in control (n = 4 embryos) and FGFi embryos (n = 5 embryos), normalized to the initial time point (100%; red dashed line). Lines represent mean values, and shaded regions indicate s.e.m. Statistical comparisons between control and FGFi embryos were performed at 180 min using two-tailed unpaired t-tests. **f,g,** Corresponding tissue-deformation meshes showing relative changes in mesh element ML width in control (**f**) and FGFi (**g**) embryos. Color coding indicates ML shortening (Short.; red), lengthening (Length.; blue) and no change (white) relative to the initial time point. **h,** Quantification of relative mesh ML width over 180 min in control (n = 4 embryos) and FGFi embryos (n = 5 embryos), normalized to the initial time point (100%; red dashed line). Lines represent mean values, and shaded regions indicate s.e.m. Statistical comparisons between control and FGFi embryos were performed at 180 min using two-tailed unpaired t-tests. **i,** Frontal views of control and FGF-inhibited quail embryos, showing SOX2 immunofluorescence staining (magenta), E-cadherin staining (greyscale) and DAPI-labelled nuclei (blue). Dashed white outlines delineate the JZ. White arrowheads indicate Hensen’s node. PS, primitive streak. **j,** Three-dimensional reconstructions of the JZ in control and FGFi embryos, with corresponding transverse optical sections showing DAPI-labelled nuclei. Magenta renderings represent the reconstructed JZ. Yellow planes indicate the positions of the transverse sections. Dashed lines delineate the dorsal (purple) and ventral (yellow) tissue surfaces, and double-headed arrows indicate dorsoventral (DV) thickness. **k–m,** Quantification of the DV thickness (**k**), ML width (**l**) and anteroposterior (AP) length (**m**) of the JZ in control and FGFi embryos. Measurements are normalised to the mean values of control embryos (red dashed lines, 1.0). Each dot represents one embryo (n = 3 embryos per group). Data are presented as mean ± s.e.m. Two-tailed unpaired t-test. Scale bars, 300 µm (**b**), 100 µm (**c,d,f,g,i**) and 30 µm (**j**).

To determine whether these defects in tissue dynamics ultimately compromise convergent thickening, embryos were treated with 10 μM infigratinib or DMSO at 5ss, fixed at 10ss, and analyzed using the three-dimensional morphometric approach described above (Fig. 3i,j). Compared with control embryos, FGF-inhibited embryos showed a 47.82% ± 2.33% (mean ± s.e.m.) reduction in DV thickness (Fig. 3k) and a 62.00% ± 11.84% increase in ML width of the junctional neural tube (Fig. 3l), indicating a failure of convergent thickening. No significant difference in AP length was observed between control and FGF-inhibited embryos (Fig. 3m).

Together, these results support a critical role for FGF-dependent medial cell ingression in convergent thickening.

### Medial cell ingression requires FGF signaling in both the junctional zone and flanking non-neural ectoderm

We next investigated how FGF signaling regulates the observed cell ingression. We first examined FGF pathway activity by immunostaining for phosphorylated extracellular signal-regulated kinase (p-ERK), a well-established downstream readout of FGF signaling^36^. At 5ss, when junctional neurulation initiates, strong p-ERK staining was detected in the junctional zone, with little to no detectable staining in the anterior neural tube (Fig. 4a–c). Notably, strong p-ERK staining was also observed in the NNE flanking the junctional zone (Fig. 4a–c). This raised the question of whether FGF signaling regulates medial cell ingression through its activity within the junctional zone, the surrounding NNE, or both. However, as pharmacological FGF inhibition disrupts signaling in both tissues, this approach cannot distinguish their respective contributions to medial cell ingression. To address this, we electroporated a dominant-negative FGFR1 construct^37^ (DN-FGFR1-IRES-H2B-EGFP; hereafter DN-FGFR1) into either the junctional zone or NNE, allowing tissue-specific inhibition of FGF signaling and visualization of targeted cells by nuclear EGFP fluorescence (Fig. 4d).

**Fig. 4.**
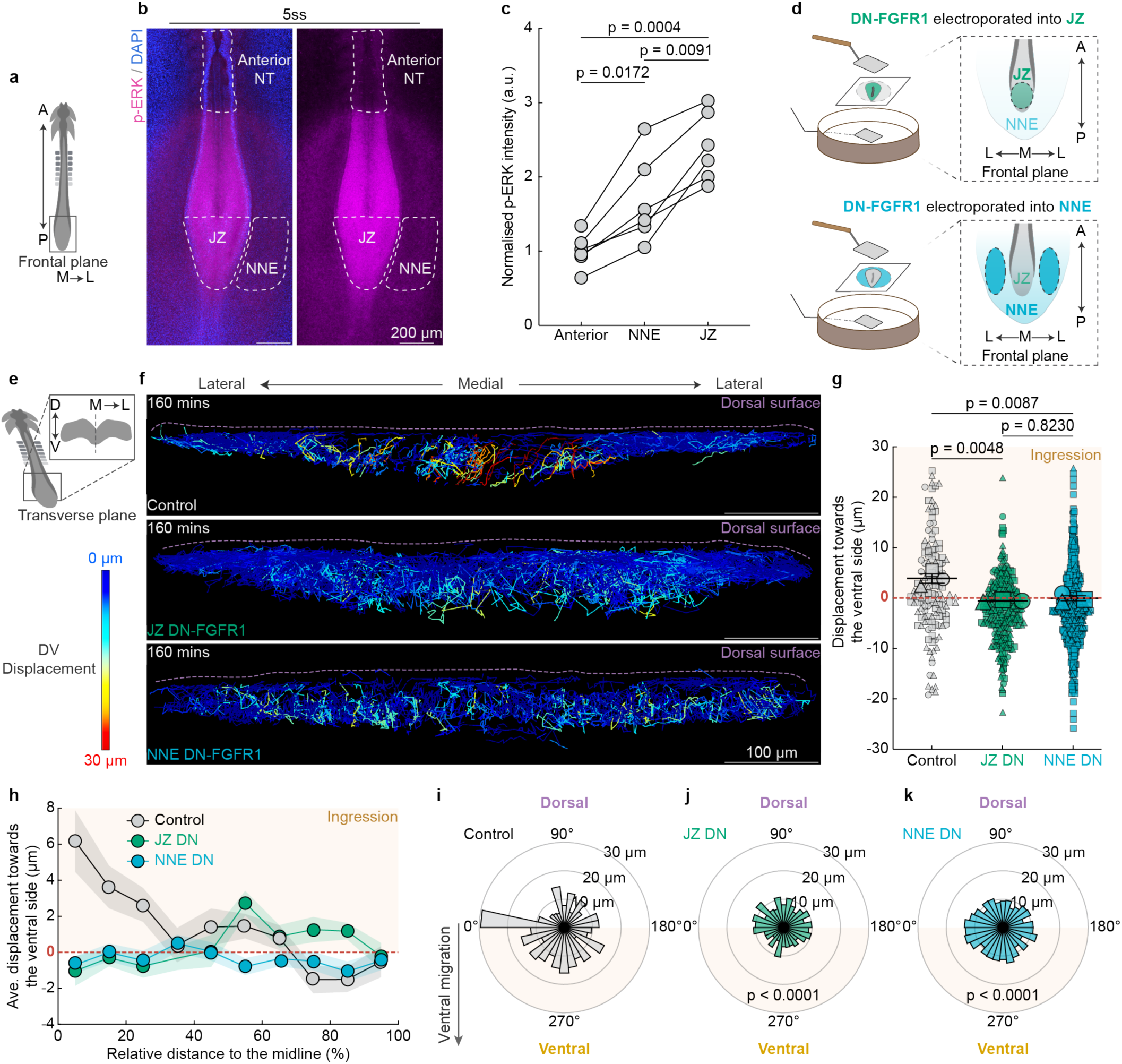
Medial cell ingression requires FGF signaling in both the junctional zone and flanking non-neural ectoderm. **a,** Schematic illustrating the frontal view of a quail embryo. **b,** Frontal views of a 5ss quail embryo showing phosphorylated extracellular signal-regulated kinase (p-ERK) immunofluorescence (magenta) and DAPI-labelled nuclei (blue). Dashed white outlines delineate the junctional zone (JZ), surrounding non-neural ectoderm (NNE) and anterior neural tube (NT). **c,** Quantification of normalized p-ERK fluorescence intensity in the anterior NT, NNE and JZ at 5ss. Connected dots represent measurements from the same embryo (n = 6 embryos). One-way repeated-measures ANOVA followed by Tukey’s multiple comparisons test. **d,** Schematics illustrating selective electroporation of dominant-negative FGFR1 (DN-FGFR1) into either the JZ or NNE. **e,** Schematic illustrating the transverse view of the JZ. **f,** Representative three-dimensional trajectories of individual JZ cells tracked over 160 min in control embryos and embryos with JZ- or NNE-specific DN-FGFR1 electroporation. For NNE-specific inhibition, JZ nuclei were independently labelled with H2B-EBFP for cell tracking. Trajectories are color-coded according to dorsoventral (DV) displacement (color scale, 0–30 μm). Dashed purple lines indicate the dorsal tissue surface. **g,** Quantification of the ventral displacement of medial JZ cells in control (n = 139 tracks from 3 embryos), JZ DN-FGFR1 (n = 284 tracks from 3 embryos) and NNE DN-FGFR1 embryos (n = 490 tracks from 3 embryos). Each point represents one tracked cell. Data are presented as mean ± s.e.m. Statistical comparisons were performed on embryo-level mean values using one-way ANOVA followed by Tukey’s multiple comparisons test. **h,** Average ventral displacement of JZ cells along the mediolateral (ML) axis, plotted against their relative distance from the midline in control (n = 713 tracks from 3 embryos), JZ DN-FGFR1 (n = 745 tracks from 3 embryos) and NNE DN-FGFR1 embryos (n = 2248 tracks from 3 embryos). Lines represent mean values, and shaded regions indicate s.e.m. **i–k,** Polar plots showing the magnitude and direction of medial JZ cell displacement in control (**i**), JZ DN-FGFR1 (**j**) and NNE DN-FGFR1 (**k**) embryos (n = 139 tracks from 3 control embryos, n = 284 tracks from 3 JZ DN-FGFR1 embryos and n = 490 tracks from 3 NNE DN-FGFR1 embryos). Kolmogorov–Smirnov test comparing the JZ DN-FGFR1 and NNE DN-FGFR1 groups separately with the control group. Scale bars, 200 μm (b) and 100 μm (f).

We first investigated whether FGF signaling within the junctional zone itself is required for cell ingression. Embryos were electroporated with DN-FGFR1 or a control plasmid expressing H2B-EGFP specifically into the junctional zone at 1ss. After developing to 5ss, embryos were imaged live for 3 hours to track individual cell movements along the DV axis (Fig. 4e,f). In control embryos, we observed a medial-to-lateral gradient of ventral displacement (Fig. 4f,h, Supplementary Fig. 4a and Supplementary Video 2), with medial junctional zone cells exhibiting pronounced ventral movement (4.40 ± 0.48 μm, mean ± s.e.m.), whereas lateral cells exhibited only limited ventral displacement (-0.90 ± 1.17 μm; Fig. 4h and Supplementary Fig. 5), consistent with our previous findings^15^. By contrast, junctional zone-specific inhibition of FGF signaling significantly reduced the ventral displacement of medial cells (-0.50 ± 0.88 μm; Fig. 4f–h, Supplementary Fig. 4b and Supplementary Video 2). This was accompanied by a significant loss of ventral directionality (Fig. 4i,j and Supplementary Fig. 6a,b). Consistent with our previous finding that the FGF–SLUG signaling axis regulates cell ingression in the junctional zone^15^, our targeted FGF inhibition and quantitative live-imaging analyses further confirm that FGF signaling within the junctional zone itself is required for junctional zone cell ingression.

We next investigated whether FGF signaling in the surrounding NNE also contributes to junctional zone cell ingression. To address this, we selectively electroporated DN-FGFR1 into the NNE to inhibit FGF signaling, while independently electroporating an H2B-EBFP expression plasmid into the junctional zone to label nuclei for cell tracking (Fig. 4d). NNE-specific inhibition of FGF signaling significantly reduced the ventral displacement of medial junctional zone cells (0.04 ± 0.48 μm; Fig. 4f–h, Supplementary Fig. 4c and Supplementary Video 2), despite the perturbation being restricted to the neighboring NNE. This was accompanied by a significant loss of ventral directionality, resembling the defects observed following junctional zone-specific FGF inhibition (Fig. 4i–k and Supplementary Fig. 6a–c). Together, the presence of strong p-ERK signal in both the junctional zone and NNE (Fig. 4b,c), combined with the similar phenotypes following junctional zone- and NNE-specific DN-FGFR1 expression (Fig. 4f–k), demonstrates that junctional zone cell ingression depends on FGF signaling in both tissues. These findings reveal an unexpected non-cell-autonomous role for FGF signaling in the NNE in regulating junctional zone cell ingression.

### FGF signaling in the non-neural ectoderm maintains ECM permissiveness for junctional zone cell ingression

We next investigated the mechanism underlying this unanticipated non-cell-autonomous contribution from the NNE. Previous work has shown that junctional zone cells ingress through a specialized ECM-free zone^15,38^. ECM microenvironments are established and maintained through coordinated cell-autonomous and non-cell-autonomous mechanisms, ranging from the production of matrix components by specific cell populations to their deposition, degradation and remodeling at target sites^39–41^. Given that FGF signaling has been implicated in ECM regulation in other developmental contexts^42–45^, we next asked whether FGF activity contributes to maintaining the ECM-free environment within the junctional zone.

To test this hypothesis, embryos were treated with 10 μM infigratinib at 1ss or with DMSO as a control, fixed at 7ss, and immunostained to visualize fibronectin deposition. Based on our previous finding that fibronectin and the basement membrane protein laminin exhibit highly similar distributions in the junctional zone, we used fibronectin deposition as a proxy for ECM localization^15^. Strikingly, inhibition of FGF signaling induced ectopic fibronectin accumulation beneath the junctional zone, forming a prominent ECM barrier above which junctional zone cells accumulated and failed to ingress (Fig. 5a–c). These findings indicate that FGF signaling is required to maintain the ECM-free environment beneath the junctional zone that allows efficient cell ingression.

**Fig. 5.**
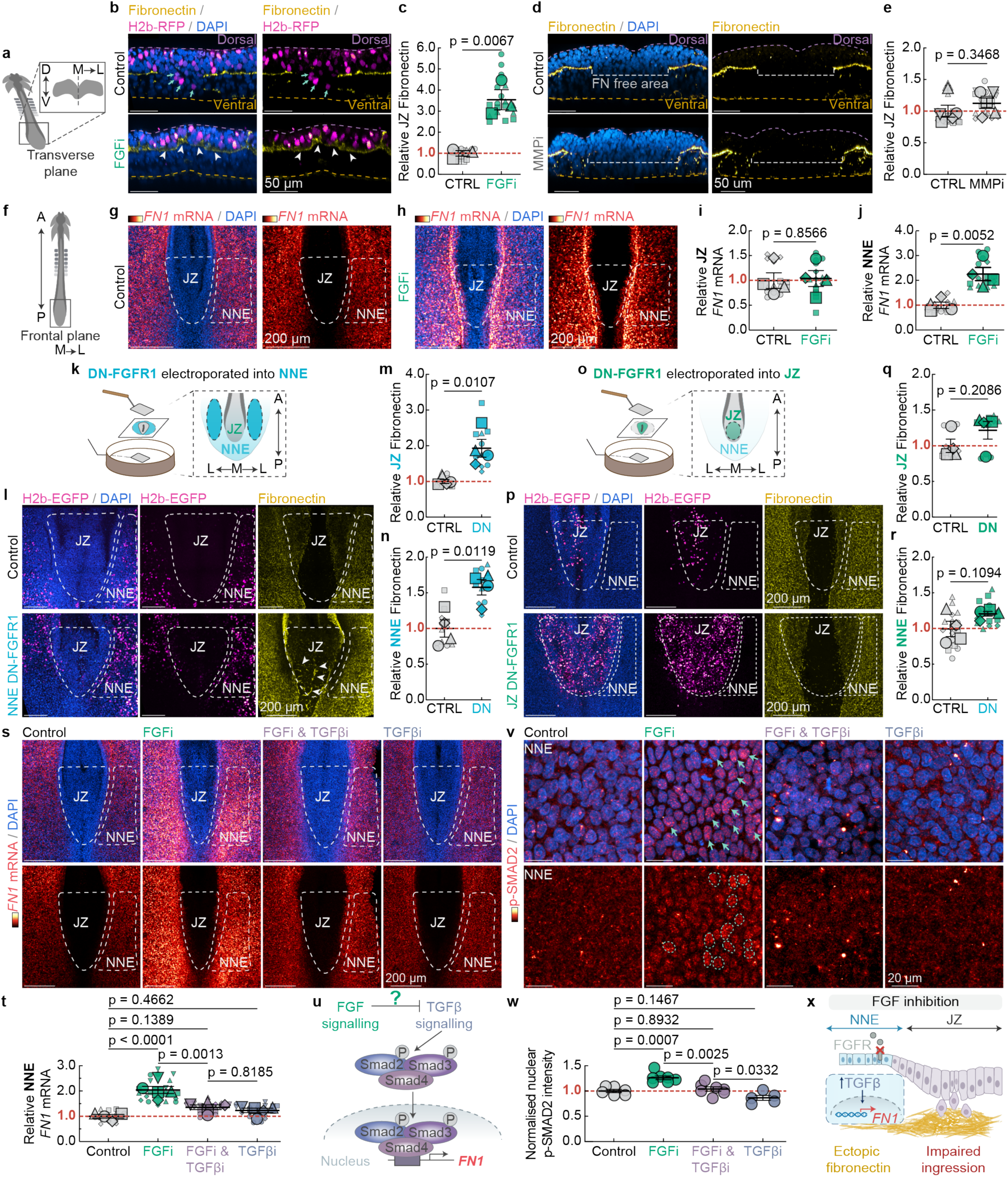
FGF signaling in the non-neural ectoderm maintains ECM permissiveness for junctional zone cell ingression. **a,** Schematic illustrating the transverse view of the junctional zone (JZ). **b,** Transverse sections of embryos treated with DMSO (control) or infigratinib (FGFi) from 1ss to 7ss, showing fibronectin immunofluorescence (yellow), H2B-RFP-labelled nuclei (magenta) and DAPI-labelled nuclei (blue). Cyan arrows indicate medial JZ cell ingression through the fibronectin-free region in control embryos. White arrowheads indicate ectopic fibronectin accumulation beneath the JZ. Dashed lines delineate the dorsal (purple) and ventral (yellow) tissue surfaces. **c,** Quantification of relative fibronectin fluorescence intensity within the JZ in control and FGFi embryos (n = 3 embryos per group, 4 regions of interest (ROIs) per embryo). **d,** Transverse sections of control embryos and embryos treated with GM6001 (MMPi) from 1ss to 7ss, showing fibronectin immunofluorescence (yellow) and DAPI-labelled nuclei (blue). The fibronectin-free region is indicated. **e,** Quantification of relative fibronectin fluorescence intensity within the JZ in control and MMPi embryos (n = 5 embryos per group, 4 ROIs per embryo). **f,** Schematic illustrating the frontal view of the JZ. **g,h,** Frontal views of control (**g**) and FGFi (**h**) embryos at 7ss, showing *FN1* mRNA expression (red) detected by in situ hybridisation and DAPI-labelled nuclei (blue). Dashed white outlines delineate the JZ and surrounding non-neural ectoderm (NNE). **i,j,** Quantification of relative *FN1* mRNA expression within the JZ (**i**) and NNE (**j**) in control and FGFi embryos (n = 4 embryos per group, 4 ROIs per embryo). **k,** Schematic illustrating selective electroporation of dominant-negative FGFR1 (DN-FGFR1) into the NNE. **l,** Frontal views of control and NNE DN-FGFR1 embryos at 7ss, showing H2B-EGFP fluorescence (magenta), DAPI-labelled nuclei (blue) and fibronectin immunofluorescence (yellow). Dashed white outlines delineate the JZ and NNE. The white arrowheads indicate the ectopic fibronectin accumulation in the JZ in NNE DN-FGFR1 embryos. **m,n,** Quantification of relative fibronectin fluorescence intensity within the JZ (**m**) and NNE (**n**) in control and NNE DN-FGFR1 embryos (n = 4 embryos per group, 3 ROIs per embryo). **o,** Schematic illustrating selective electroporation of DN-FGFR1 into the JZ. **p,** Frontal views of control and JZ DN-FGFR1 embryos at 7ss, showing H2B-EGFP fluorescence (magenta), DAPI-labelled nuclei (blue) and fibronectin immunofluorescence (yellow). Dashed white outlines delineate the JZ and NNE. **q,r,** Quantification of relative fibronectin fluorescence intensity within the JZ (**q**) and NNE (**r**) in control and JZ DN-FGFR1 embryos (n = 4 embryos per group, 3 ROIs per embryo). **s,** Frontal views of embryos treated with DMSO (control), infigratinib (FGFi), infigratinib combined with SB431542 (FGFi + TGFβi), or SB431542 alone (TGFβi) from 1ss to 7ss, showing *FN1* mRNA expression (red) and DAPI-labelled nuclei (blue). Dashed white outlines delineate the JZ and NNE. **t,** Quantification of relative *FN1* mRNA expression within the NNE in the four treatment groups (n = 4 embryos for control and FGFi + TGFβi, and n = 5 embryos for FGFi and TGFβi; 3 ROIs per embryo). **u,** Schematic illustrating the proposed interaction between FGF and TGFβ–SMAD signaling in regulating *FN1* expression. **v,** Frontal views of the non-neural ectoderm (NNE) in embryos under the same four treatment conditions, showing phosphorylated SMAD2 (pSMAD2) immunofluorescence (red) and DAPI-labelled nuclei (blue). **w,** Quantification of nuclear pSMAD2 enrichment within the NNE across the four treatment groups (Control, n = 31,032 cells from 6 embryos; FGFi, n = 22,673 cells from 7 embryos; TGFβi, n = 25,095 cells from 5 embryos; FGFi + TGFβi, n = 32,974 cells from 7 embryos). **x,** Schematic summarizing the proposed role of FGF signaling in the NNE in maintaining an extracellular matrix (ECM)-free environment permissive for JZ cell ingression under physiological conditions and following FGF inhibition. Each point represents one ROI in **c,e,i,j,m,n,q,r,t** and one embryo in **w.** Data are presented as mean ± s.e.m. Statistical comparisons were performed on embryo-level mean values using two-tailed unpaired t-test in **c,e,i,j,m,n,q,r,** and one-way ANOVA followed by Tukey’s multiple comparisons test in **t,w.** Scale bars, 50 μm (**b,d,v**) and 200 μm (**g,h,l,p,s**).

To determine how FGF signaling regulates ECM accumulation, we first hypothesized that it maintains the ECM-free zone by promoting matrix degradation through matrix metalloproteinases (MMPs)^46^. The broad-spectrum MMP inhibitor GM6001 has previously been used to perturb MMP-dependent morphogenesis and ECM remodeling in avian embryos^47–49^. Embryos were treated with 10 μM MMP inhibitor GM6001^50^ at 1ss or DMSO as a control, fixed at 7ss, and stained to visualize fibronectin accumulation. Pharmacological inhibition of MMP activity did not lead to ectopic fibronectin deposition in the junctional zone (Fig. 5d,e), suggesting that MMP activity is not a major contributor to maintenance of the ECM-free environment.

We next tested whether FGF signaling maintains the ECM-free region by suppressing fibronectin synthesis within cells of the junctional zone. Embryos were treated with 10 μM infigratinib at 1ss or with DMSO as a control, fixed at 7ss, and analyzed by *in situ* hybridization to assess *FN1* mRNA expression. *FN1*, which encodes fibronectin^51,52^, was not transcribed within the junctional zone in control conditions (Fig. 5f,g). FGF inhibition did not induce detectable *FN1* transcription within the junctional zone (Fig. 5h,i), indicating that the ectopic fibronectin accumulation beneath the junctional zone does not result from increased fibronectin synthesis within junctional zone cells following FGF perturbation. Unexpectedly, *FN1* transcription was markedly increased in the surrounding NNE following FGF inhibition (Fig. 5j), suggesting that ectopic ECM accumulation in the junctional zone may originate from enhanced *FN1* expression in the NNE rather than from the junctional zone *per se*.

To directly test this idea, we selectively inhibited FGF signaling in the NNE by electroporating the DN-FGFR1 construct at 1ss into the NNE, without targeting the junctional zone (Fig. 5k). Embryos were fixed at 7ss and immunostained to visualize fibronectin deposition. Remarkably, targeted disruption of FGF activity in the NNE was sufficient to induce ectopic fibronectin deposition within the junctional zone (Fig. 5l,m). By contrast, inhibition of FGF signaling restricted to the junctional zone failed to trigger ectopic fibronectin deposition (Fig. 5o–r), indicating that loss of FGF activity in the NNE is both necessary and sufficient to cause the aberrant fibronectin accumulation. FGF inhibition in the NNE also led to increased fibronectin deposition within the NNE *per se* (Fig. 5l,n), consistent with the elevated *FN1* transcription observed after pharmacological FGF inhibition (Fig. 5h,j).

Together, these findings demonstrate that FGF signaling in the NNE suppresses NNE *FN1* expression and prevents ectopic fibronectin deposition beneath the adjacent junctional zone, thereby maintaining an ECM environment permissive for cell ingression.

### FGF signaling restrains TGFβ activity to suppress *FN1* transcription in the non-neural ectoderm

We next investigated the molecular mechanism through which FGF signaling suppresses *FN1* transcription in the NNE. Transforming growth factor-beta (TGFβ) signaling is a potent inducer of fibronectin expression across diverse developmental contexts^53,54^, while FGF signaling has been reported to antagonize TGFβ pathway activity^55–57^. We therefore hypothesized that FGF suppresses *FN1* transcription in the NNE by restraining TGFβ signaling. To test this, embryos were treated at 1ss with 10 μM infigratinib, either alone or in combination with 100 μM SB431542 to inhibit TGFβ signaling^58^ and fixed at 7ss for analysis of *FN1* mRNA expression in the NNE. Consistent with our hypothesis, inhibition of TGFβ signaling completely prevented the increase in *FN1* transcription induced by FGF inhibition, restoring *FN1* expression to a level indistinguishable from DMSO-treated control embryos (Fig. 5s,t). These results demonstrate that TGFβ signaling mediates the increase in *FN1* transcription following FGF inhibition.

Canonical TGFβ signaling is transduced through phosphorylation of SMAD2/3, which form complexes with SMAD4 and accumulate in the nucleus to regulate target gene transcription^59,60^. We therefore asked whether FGF signaling antagonizes TGFβ pathway activity by limiting the nuclear accumulation of activated SMADs (Fig. 5u). To test this, we examined the nuclear enrichment of phosphorylated SMAD2 (pSMAD2), a canonical readout of TGFβ pathway activation^60^. Embryos were treated at 1ss with 10 μM infigratinib, either alone or in combination with 100 μM SB431542, fixed at 7ss, and immunostained for pSMAD2. Under physiological conditions, pSMAD2 showed relatively low nuclear enrichment in the NNE (Fig. 5v,w). FGF inhibition markedly increased nuclear pSMAD2 enrichment, indicating enhanced TGFβ pathway activity following loss of FGF signaling (Fig. 5v,w). Importantly, concomitant inhibition of TGFβ signaling largely prevented the increase in nuclear pSMAD2 induced by FGF inhibition (Fig. 5v,w). Together, these findings demonstrate that FGF signaling antagonizes TGFβ–SMAD activity to restrain *FN1* transcription in the NNE (Fig. 5x).

### FGF-dependent convergent thickening is required for the primary-to-secondary neural tube transition

Our findings demonstrate that FGF signaling performs distinct but complementary functions in neighboring tissues to coordinate the three-dimensional morphogenesis of the junctional zone. Convergent thickening represents the tissue-scale integration of these cellular behaviors and cross-tissue interactions at the interface between primary and secondary neurulation^15,16,61^. We therefore asked whether this early tissue transformation is required to establish continuity between the primary and secondary neural tubes (Fig. 6a). To test this, we electroporated the DN-FGFR1 construct at 1ss to inhibit FGF signaling and disrupt convergent thickening, and analyzed embryos at approximately 23ss, when the junctional NT is fully formed and secondary neurulation is progressing posteriorly^15,16,38,61^.

**Fig. 6.**
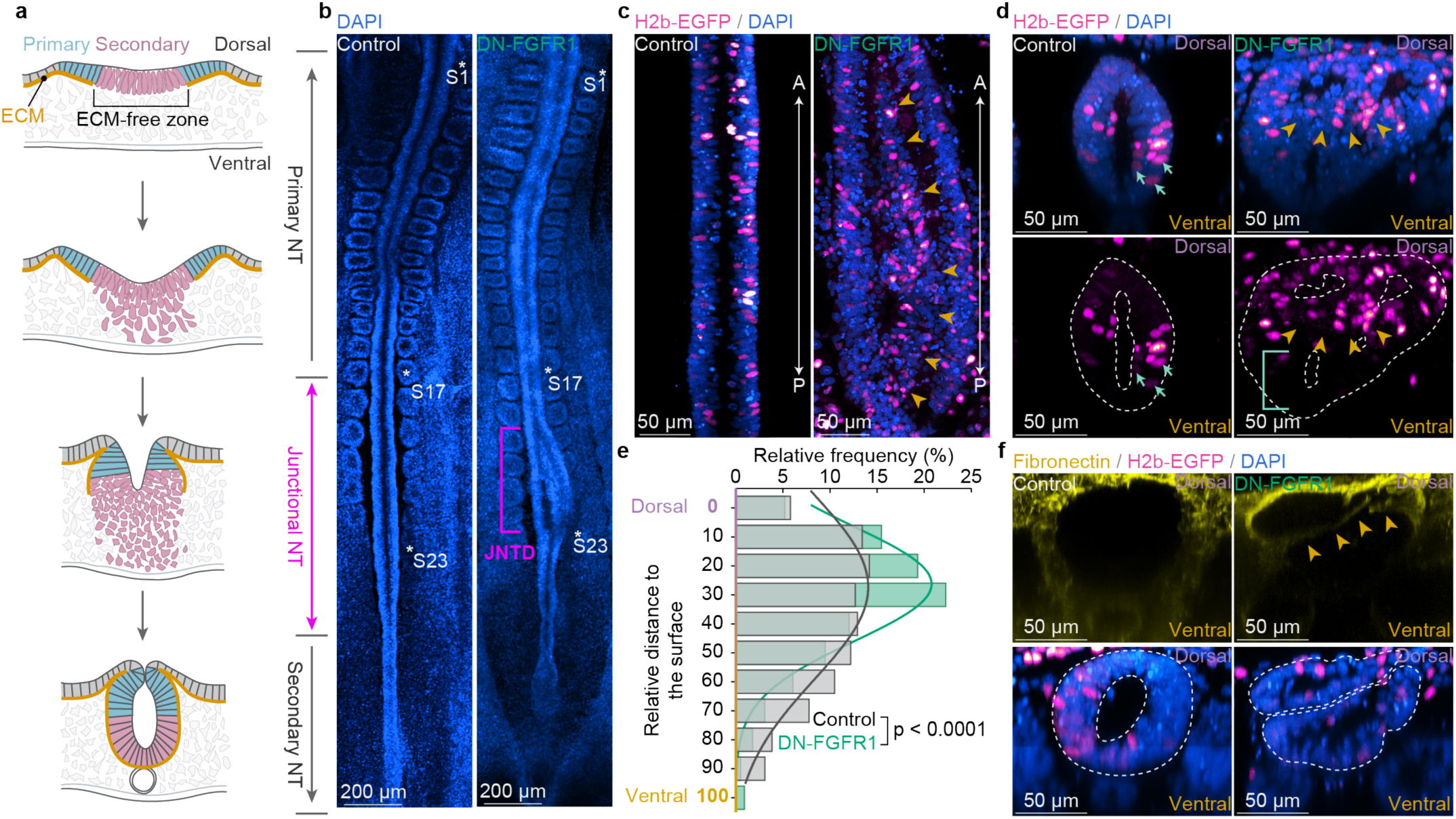
FGF-coordinated convergent thickening establishes three-dimensional continuity across the primary-to-secondary neural tube transition. **a,** Schematic illustrating the morphogenetic transition from the primary neural tube to the secondary neural tube through junctional neurulation. Blue and pink cells represent the primary and secondary neural tube populations, respectively, and yellow lines represent the extracellular matrix (ECM). **b,** Frontal views of control and dominant-negative FGFR1 (DN-FGFR1) embryos at 23ss, showing DAPI-labelled nuclei (blue). The primary, junctional and secondary neural tube (NT) regions are indicated on the left. White asterisks indicate somite positions, and the magenta bracket highlights the region of junctional neural tube defect (JNTD). **c,** Enlarged frontal views of the junctional neural tube in control and DN-FGFR1 embryos, showing H2B-EGFP fluorescence (magenta) and DAPI-labelled nuclei (blue). Yellow arrowheads indicate abnormal cell accumulation in DN-FGFR1 embryos. **d,** Transverse sections of the junctional neural tube in control and DN-FGFR1 embryos at 23ss, showing H2B-EGFP fluorescence (magenta) and DAPI-labelled nuclei (blue). Dashed white outlines in the lower panels delineate the neural tube boundaries and lumen. Cyan arrowheads indicate ventrally positioned cells in control embryos, whereas yellow arrowheads indicate abnormally retained cells in DN-FGFR1 embryos. The cyan bracket highlights the ventral region lacking labelled cells in DN-FGFR1 embryos. **e,** Quantification of the relative frequency distribution of labelled cells along the dorsoventral (DV) axis in control (n = 407 cells from 4 embryos) and DN-FGFR1 embryos (n = 234 cells from 4 embryos). Cell positions are normalized to the DV extent of the tissue, from the dorsal surface (0%, purple) to the ventral surface (100%, yellow). Kolmogorov–Smirnov test. **f,** Transverse sections of control and DN-FGFR1 embryos, showing fibronectin immunofluorescence staining (yellow), H2B-EGFP fluorescence (magenta) and DAPI-labelled nuclei (blue). Yellow arrowheads indicate ectopic fibronectin accumulation within the junctional neural tube of DN-FGFR1 embryos. Dashed white outlines in the lower panels delineate the neural tube boundaries and lumen. Scale bars, 200 μm (**b**) and 50 μm (**c,d,f**).

In control embryos, the junctional neural tube formed a seamless transition between the rostrodorsal primary neural tube and the caudoventral secondary neural tube (Fig. 6b,c), with a single continuous lumen extending along the anteroposterior axis (Fig. 6d). In contrast, embryos in which FGF signaling was perturbed at early stages exhibited defective junctional neural tube formation (Fig. 6b,c). Notably, these embryos displayed abnormal accumulation of cells within the lumen of the junctional neural tube (Fig. 6c,d). These retained cells remained dorsally positioned and failed to translocate into the ventral portion of the junctional neural tube (Fig. 6d). Quantitative analysis of cell positions along the DV axis further revealed a significant increase in dorsally located cells following FGF signaling perturbation (Fig. 6e). As a result, the aberrant cell retention physically separated the rostrodorsal primary and the caudoventral secondary neural tube, generating multiple lumens and preventing their integration into a single continuous tube (Fig. 6d,e).

Because our earlier results showed that convergent thickening depends on an FGF-maintained ECM environment permissive for cell ingression, we next asked whether the later defects in cell positioning were accompanied by ectopic ECM deposition. Consistent with our hypothesis, early disruption of FGF signaling resulted in ectopic fibronectin accumulation within the junctional neural tube at 23ss (Fig. 6f), thereby creating a physical barrier that disrupts unification of the primary and secondary neural tubes.

Together, these findings show that early FGF-coordinated ECM deposition and convergent thickening are required to establish three-dimensional continuity between the primary and secondary neural tubes (Fig. 7).

**Fig. 7.**
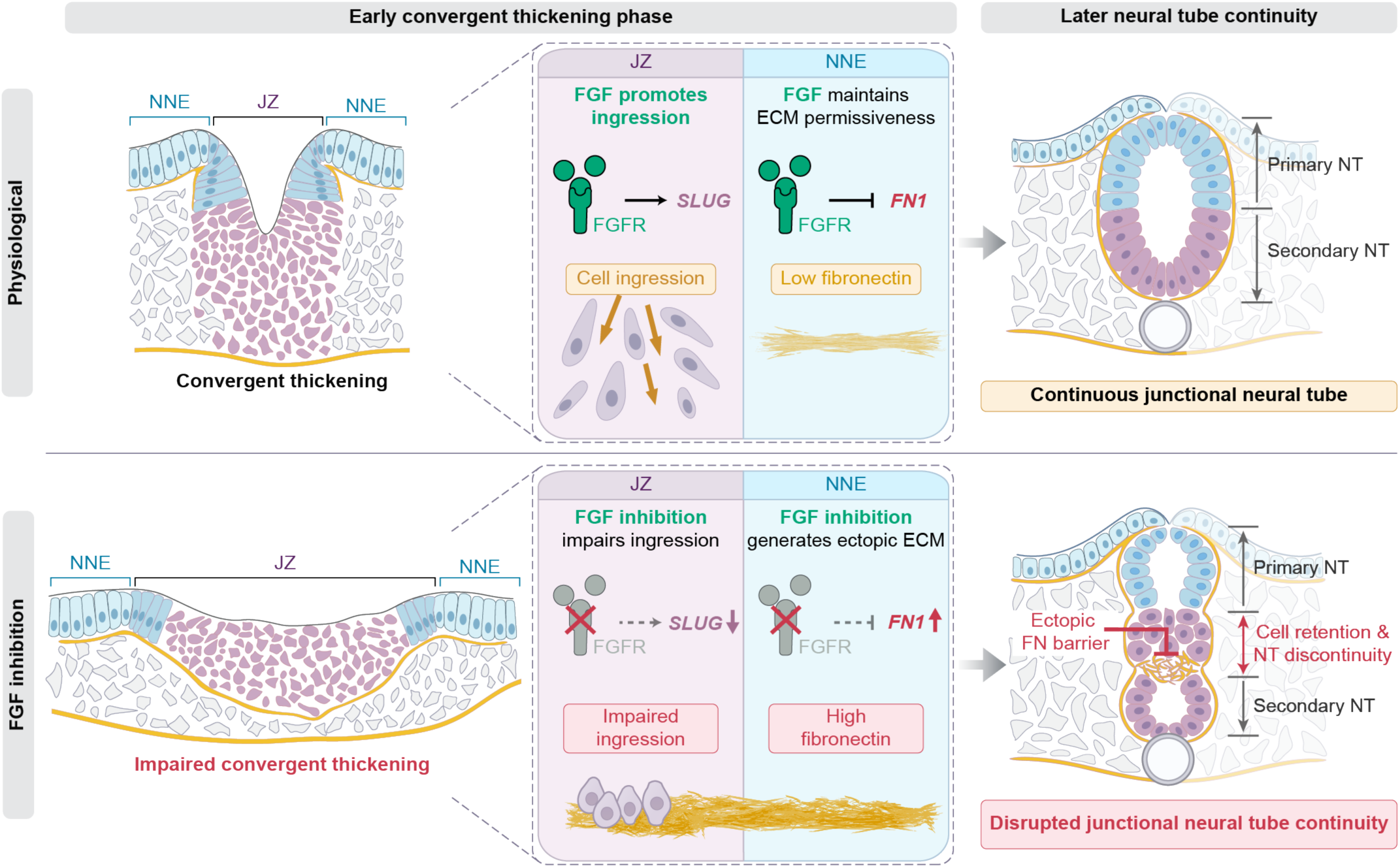
Cross-tissue FGF signaling coordinates convergent thickening and the primary-to-secondary neural tube transition. Schematic summarizing the proposed mechanisms coordinating junctional neural tube morphogenesis under physiological conditions (top) and following FGF inhibition (bottom). During early junctional neurulation, FGF signaling in the junctional zone (JZ) promotes cell ingression, while FGF signaling in the surrounding non-neural ectoderm (NNE) restrains TGFβ–SMAD activity and *FN1* expression, maintaining an extracellular matrix (ECM)-free environment permissive for cell ingression. Together, these tissue-specific functions support convergent thickening and the subsequent establishment of continuity between the primary and secondary neural tubes. Following FGF inhibition, impaired cell ingression and ectopic fibronectin accumulation disrupt convergent thickening, accompanied by abnormal cell retention and disruption of continuity across the primary-to-secondary neural tube transition.

## DISCUSSION

Junctional neurulation is a critical morphogenetic process that underlies the transition from primary to secondary neural tube formation^11,15,16^. By combining three-dimensional tissue reconstruction, high-resolution live imaging, tissue-specific perturbations and quantitative cell tracking in quail embryos, we reveal that convergent thickening shapes the junctional neural tube in three dimensions. We show that convergent thickening relies on cell ingression regulated by distinct but complementary FGF signaling functions in neighboring tissues. While FGF signaling within the junctional zone promotes ingression cell autonomously^15^, its activity in the adjacent NNE restricts fibronectin production, maintaining an ECM-free environment in the medial junctional zone that is permissive for ingression. Thus, signaling-dependent regulation of ECM organization provides a mechanism through which one tissue can influence the morphogenetic behavior of an adjacent tissue. Disruption of FGF signaling therefore compromises both its cell-autonomous promotion of junctional zone cell ingression and its non-cell-autonomous regulation of fibronectin production in the NNE, impairing convergent thickening and ultimately disrupting neural tube continuity across the primary-to-secondary transition. Given clinical reports of human junctional neural tube defects^17–20^ and emerging evidence linking genetic alterations in FGF signaling components to spinal dysraphisms^62–64^, our findings provide new mechanistic insights into the cellular and cross-tissue regulation of junctional neurulation, with potential implications for understanding the developmental origins of spinal malformations.

### Convergent thickening as a broadly conserved morphogenetic process

The primary-to-secondary neural tube transition presents a unique morphogenetic challenge^11^, requiring the integration of two distinct modes of neural tube formation within a continuous tissue. Here, we demonstrate that convergent thickening provides a mechanism to achieve this integration in avian embryos by coupling ML convergence with DV tissue thickening. ML convergence brings lateral JZ cells towards the midline to close the dorsal junctional neural tube and maintain continuity with the anterior primary neural tube, whereas DV thickening, driven by medial cell ingression, positions cells internally to form the ventral junctional and posterior secondary neural tubes.

Although less extensively studied than convergent extension, convergent thickening has been identified in distinct developmental contexts across vertebrate species. During *Xenopus* gastrulation, convergent thickening of the involuting marginal zone drives blastopore closure^28^, whereas in zebrafish, it helps form the internal muscle network of the atrial wall^29^. Our identification of convergent thickening during avian junctional neurulation further suggests that this morphogenetic process is broadly conserved across vertebrate species and developmental contexts. Importantly, however, the underlying mechanisms appear to differ. Whereas convergent thickening in *Xenopus* involves changes in interfacial tissue tension^28^ and in zebrafish atrial development is associated with cardiomyocyte elongation^29^, our findings identify dorsoventral cell ingression as a key cellular mechanism driving convergent thickening. Together, these observations suggest that convergent thickening represents a recurring tissue-scale morphogenetic transformation that can be achieved through distinct cellular and biomechanical mechanisms.

### Beyond mechanics: FGF signaling in the non-neural ectoderm supports neurulation

The NNE has long been recognized as an important contributor to vertebrate neural tube closure, particularly through its mechanical interactions with the neuroepithelium^65–68^. Although molecular functions of the NNE have also been identified^66,69,70^, how signaling within this neighboring tissue regulates the transition from primary to secondary neurulation is unclear. In particular, our previous study demonstrated that medial junctional zone cells undergo EMT-driven ingression through an ECM-free region beneath the junctional zone, raising the question of how this permissive extracellular microenvironment is maintained^15^. Here, we identify a previously unrecognized function of FGF signaling in the NNE, which restricts fibronectin production to maintain an ECM-free environment permissive for junctional zone cell ingression. Our data further show that this regulation involves modulation of TGFβ-associated SMAD signaling. Together, these findings extend our understanding of the NNE beyond its established mechanical roles, revealing how signaling in neighboring tissues can regulate the extracellular environment to support neural tube morphogenesis.

### The ECM as a mediator of cross-tissue morphogenetic regulation

Increasing evidence demonstrates that the ECM is an active regulator of tissue morphogenesis, influencing cellular behavior through its composition, spatial distribution and mechanical properties^71,72^. Localized ECM deposition can promote epithelial rearrangements during branching morphogenesis^73^, while dynamic ECM remodeling can regulate tissue extension^74^ and coordinate movements between neighboring tissues^72,75^. Furthermore, spatial differences in ECM composition can establish permissive and non-permissive environments that guide *in vivo* cell migration and tissue rearrangement^76,77^.

In the avian embryo, the secondary neural tube forms by *de novo* polarization and lumen formation within a condensed rod of mesenchymal cells^12,78^. These processes occur in association with the assembly of a fibronectin-containing basement membrane^78^. Our work demonstrates that FGF signaling coordinates the transition between primary and secondary neurulation by regulating both cellular behavior and the local ECM environment. Inhibition of FGF signaling results in ectopic fibronectin deposition within the junctional zone, forming barriers that separate regions of neural tissue and are associated with the formation of multiple lumens. These findings suggest that the spatial distribution of fibronectin not only establishes an environment permissive for medial cell ingression but also influences where secondary neurulation-associated epithelialization and lumen formation occur. Thus, FGF-dependent regulation of ECM deposition is critical for coordinating the distinct morphogenetic processes of primary and secondary neurulation and maintaining continuity across their junction.

### The neurulation macroenvironment

Neural tube morphogenesis is increasingly recognized as a process shaped not only by intrinsic neuroepithelial cell behaviors but also by interactions with surrounding tissues. Previous studies demonstrated that mechanical coupling between the presomitic mesoderm and neuroepithelium contributes to posterior neural tube convergence in avian embryos^3^, while more recent work in *Xenopus* revealed that migrating neural crest cells remodel the extracellular matrix to facilitate neural tube closure^5^. Our findings extend this emerging picture by demonstrating that FGF signaling in the neighboring NNE regulates the extracellular environment to support junctional zone cell ingression. Together, these observations suggest a dynamic neurulation macroenvironment, comprising neighboring tissues, extracellular matrix, molecular signals and mechanical forces that collectively influence neural tube morphogenesis. Here, we show that the transition from primary to secondary neurulation is a systems-level process, requiring the coordinated action of both the neuroepithelium and the neighboring NNE. Our findings reinforce the need to move beyond a predominantly neuroepithelial-autonomous view of neurulation, demonstrating the importance of coordinated cross-tissue interactions in morphogenesis.

## SUPPLEMENTAL FIGURES

**Supplementary Fig. 1.**
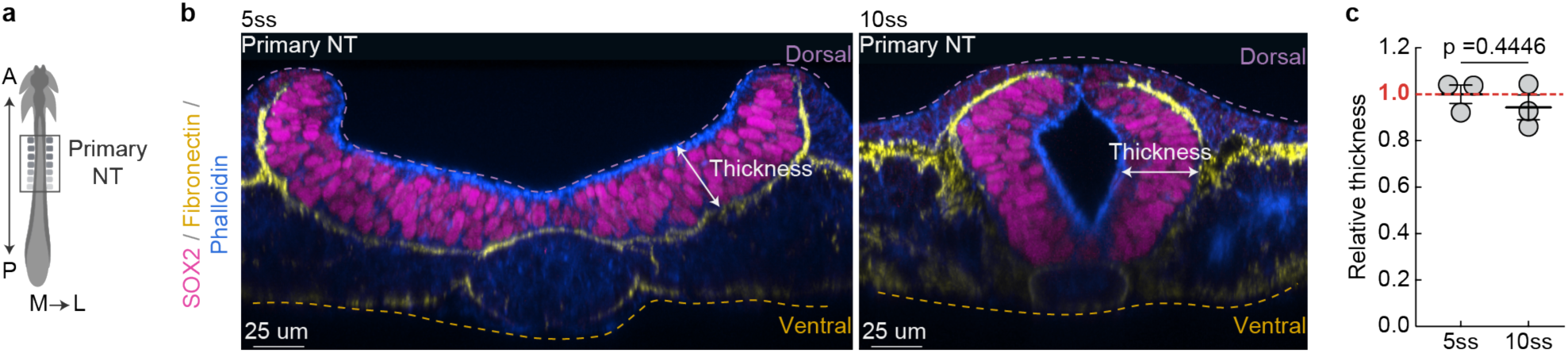
The primary neural tube does not undergo thickening, related to Fig. 1. **a,** Schematic illustrating the location of the primary neural tube (NT). **b,** Transverse sections of the primary NT at the 5- and 10-somite stages (ss), stained for SOX2 (magenta), fibronectin (yellow) and phalloidin (blue). White lines indicate the thickness of the neural tube. Scale bars, 25 μm. **c,** Quantification of relative thickness between 5ss and 10ss, showing no significant difference between stages. Each dot represents one embryo (n = 3 embryos per stage). Data are presented as mean ± s.e.m. Two-tailed unpaired t-test.

**Supplementary Fig. 2.**
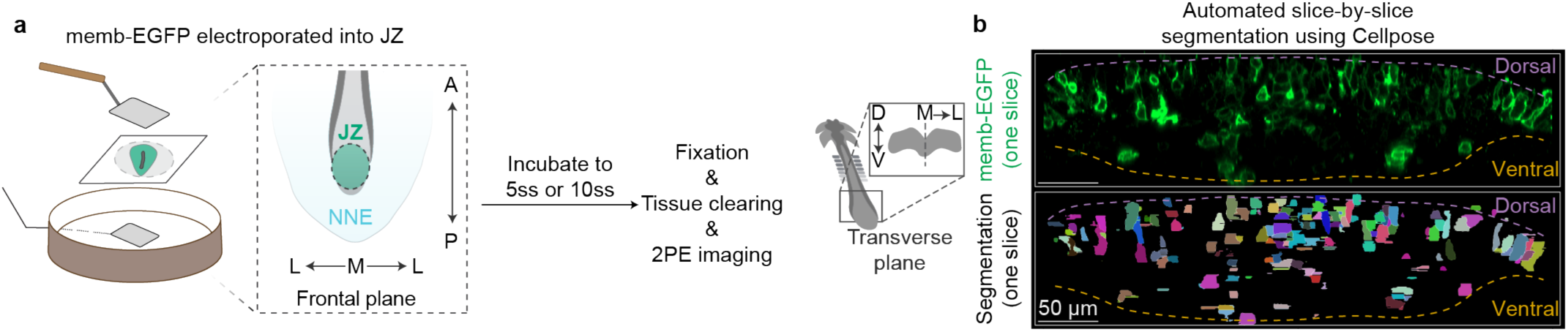
Experimental workflow for automated segmentation of junctional zone cells, related to Fig. 2. **a,** Schematic of the experimental workflow. Membrane-localized EGFP (memb-EGFP) was electroporated into the junctional zone (JZ) of quail embryos, which were then incubated to 5ss or 10ss, followed by fixation, tissue clearing and two-photon excitation (2PE) imaging. **b,** Representative transverse section showing memb-EGFP-labelled cells (green, top) and corresponding automated slice-by-slice segmentation using Cellpose (individual cells pseudocolored, bottom). Purple and yellow dashed lines indicate the dorsal and ventral boundaries, respectively. Scale bar, 50 μm.

**Supplementary Fig. 3.**
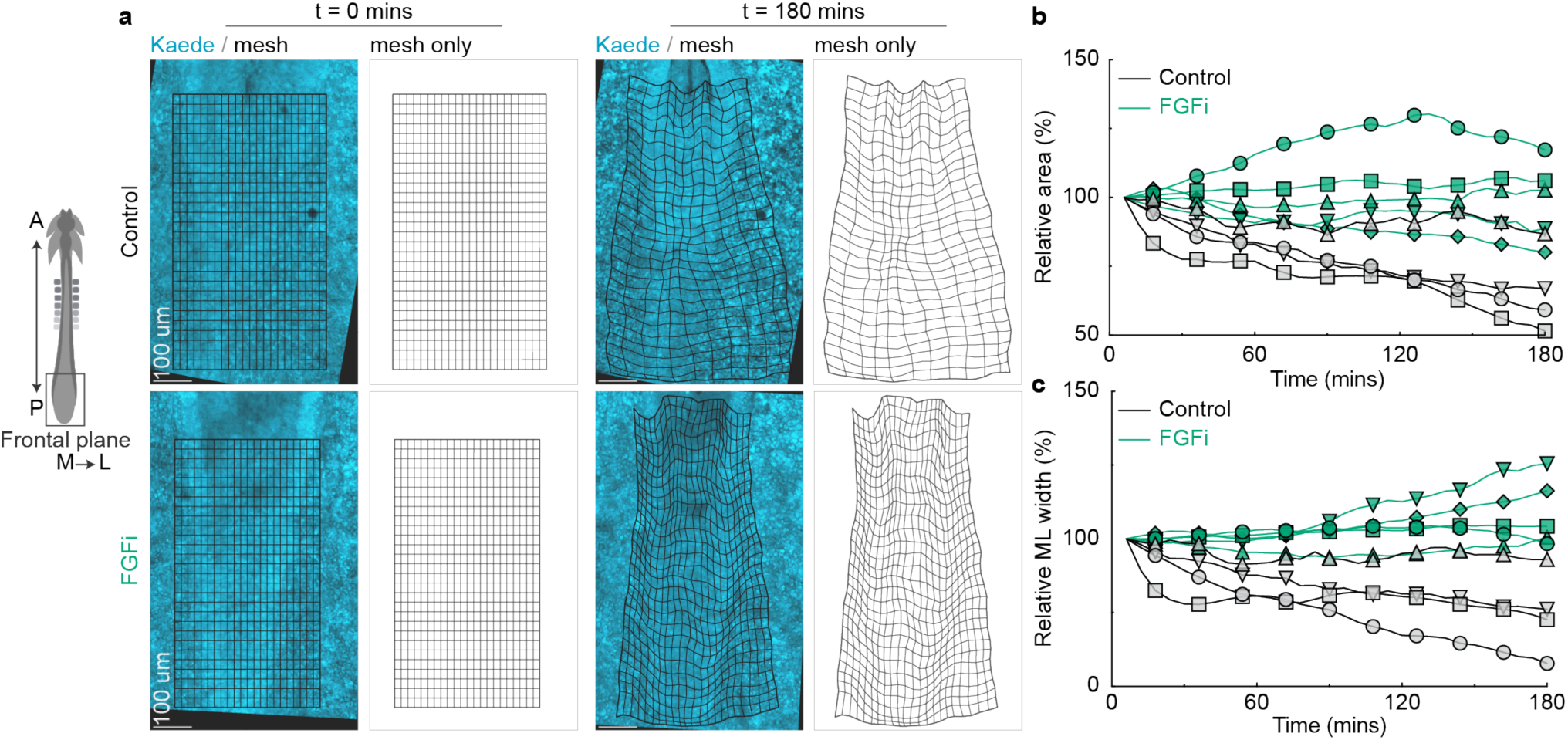
Mesh analysis of tissue deformation during junctional neurulation, related to Fig. 3. **a,** Representative images illustrating the tissue deformation mesh analysis in control and FGFi-treated transgenic quail embryos expressing Kaede. Deformation meshes were applied to the junctional zone, with mesh overlays and corresponding mesh-only views shown at 0 and 180 min. The schematic on the left indicates the region analyzed. Scale bars, 100 μm. **b,c,** Plots showing changes in relative mesh element area (**b**) and mediolateral (ML) width (**c**) over 180 min in individual control (black) and FGFi-treated (green) embryos. Values are normalized to the initial measurements at 0 min (100%). Each line represents one embryo (n = 4 control and 5 FGFi-treated embryos).

**Supplementary Fig. 4.**
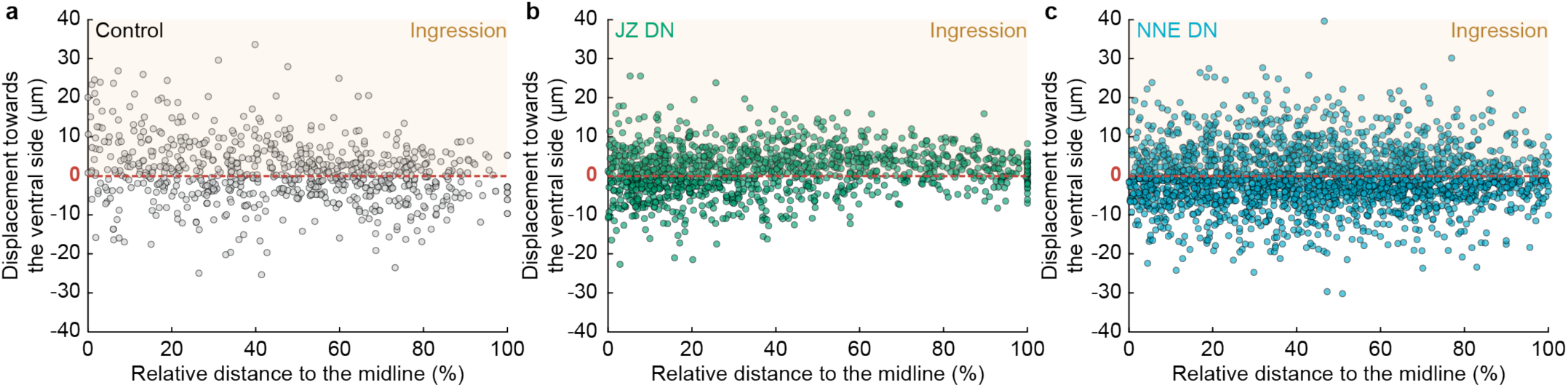
Dorsoventral cell displacement across the mediolateral axis, related to Fig. 4. **a–c,** Scatter plots showing the dorsoventral (DV) displacement of individual junctional zone (JZ) cells plotted against their relative distance from the midline in control (**a,** n = 713 tracks from 3 embryos), JZ DN-FGFR1 (**b,** n = 745 tracks from 3 embryos) and NNE DN-FGFR1 (**c,** n = 2,248 tracks from 3 embryos) embryos.

**Supplementary Fig. 5.**
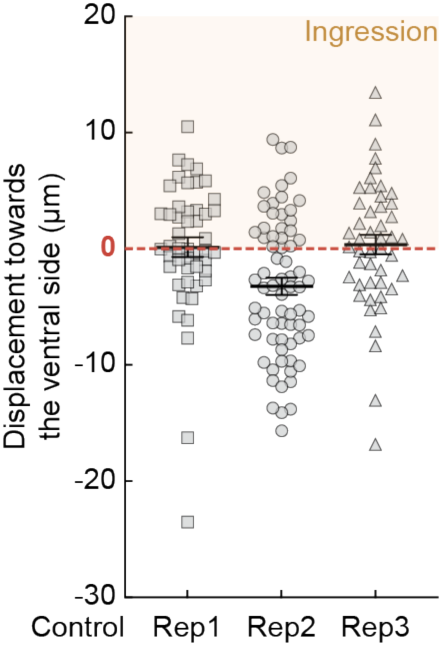
Limited ventral displacement of lateral junctional zone cells in control embryos, related to Fig. 4. Dorsoventral displacement of lateral junctional zone (JZ) cells from three independent control embryos (Rep1–Rep3). The shaded region indicates displacement towards the ventral side.

**Supplementary Fig. 6.**
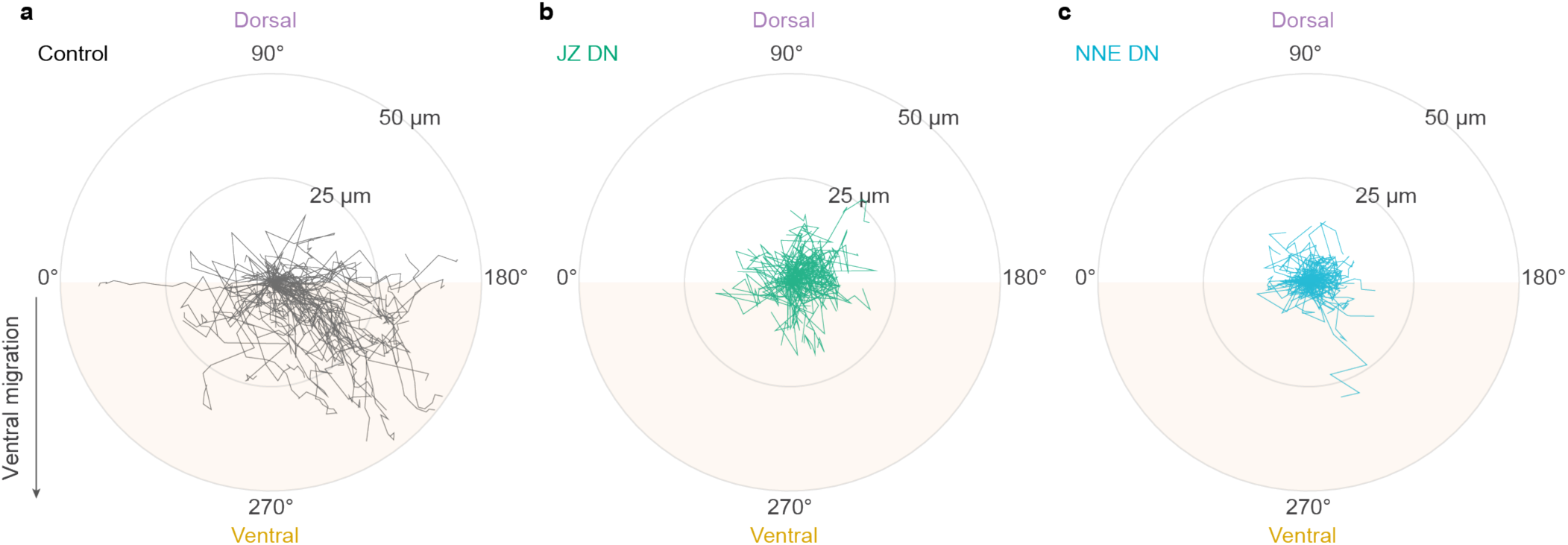
Individual cell migration trajectories corresponding to the binned polar histograms, related to Fig. 4. **a–c,** Representative cell migration trajectories in control (**a,** n = 80 tracks), JZ DN-FGFR1 (**b,** n = 73 tracks) and NNE DN-FGFR1 (**c,** n = 118 tracks) embryos. One representative embryo is shown for each condition.

## SUPPLEMENTAL INFORMATION TITLES AND LEGENDS

**Supplementary Video 1. FGF inhibition impairs tissue deformation during junctional neurulation, related to Fig. 3**

Time-lapse imaging of tissue deformation meshes in control and FGFi Kaede-expressing quail embryos over 4 hours.

**Supplementary Video 2. Tissue-specific FGF inhibition impairs medial cell ingression during junctional neurulation, related to Fig. 4**

Live imaging showing individual JZ cell trajectories in the transverse plane of control, JZ DN-FGFR1 and NNE DN-FGFR1 embryos over 160 min. Cell trajectories are color-coded according to their ventral displacement (ingression).

## MATERIALS AND METHODS

### Quail embryos

Wild-type and transgenic quail were maintained and bred at the University of Queensland in accordance with institutional guidelines and protocols approved by the University of Queensland Health Sciences Animal Ethics Committee (2023/AE000559). Fertilized quail eggs were stored at 14 °C for up to seven days before incubation at 37.5 °C and 60% relative humidity. Sex was not considered a relevant biological variable at the developmental stages examined.

### Quail embryo EC culture

Fertilized quail eggs were incubated at 37.5 °C in a humidified egg incubator (Egg Tech) for 20–30 hours to reach the desired developmental stages, as determined using the Hamburger–Hamilton (HH) staging system adapted for quail embryos^79,80^. Before embryo preparation, eggs were cooled at room temperature (RT) for approximately 1 hour and positioned horizontally on a customized egg holder. Approximately 0.5 mL of thin albumen was withdrawn from the blunt end of each egg using a 5-mL syringe (Nipro) to lower the embryo. A small window (0.5 × 0.5 cm) was created in the upper eggshell, and the egg contents were transferred onto the lid of a 35-mm sterile Petri dish, with the embryo positioned on top of the yolk. Excess albumen covering the embryo was carefully removed using Kimwipe tissue.

A square piece of Whatman filter paper (2.0 × 2.0 cm), containing a central opening (0.5 × 1.0 cm), was placed over the embryo, ensuring that the embryo was centered within the opening. The surrounding tissues were cut along the edges of the filter paper using fine scissors (Fine Science Tools), and the filter paper carrying the embryo was gently lifted from the yolk using fine forceps and placed into a 35-mm single-well dish precoated with 1 mL of agar–quail albumen mixture containing 0.3% (w/v) Bacto-agar (Becton Dickinson, 214010), 50% (v/v) thin quail albumen and 1× penicillin–streptomycin (Gibco, 15070063). The embryo was then gently washed with Hanks’ balanced salt solution (HBSS; Thermo Fisher Scientific, 14065056) using a plastic transfer pipette to remove residual yolk cells. The filter paper-mounted embryo was transferred into a clean 35-mm one-well dish pre-coated with 1 mL of agar–quail albumen mixture. The embryo was maintained in a humidified chamber at RT until further experiments.

### Quail embryo *ex ovo* electroporation

Fertilized quail eggs were incubated at 37.5 °C in a humidified incubator for 24–27 hours to reach approximately the one-somite stage (1ss) and subsequently prepared using EC culture as described above. Glass microinjection capillaries were pulled using a micropipette puller to generate fine tips, which were subsequently trimmed with fine forceps to create an opening for injection. A 5-µL plasmid solution containing DNA (1–2 µg/µL), 6% sucrose (Sigma-Aldrich, S0389-500G) and 0.05% Fast Green (Sigma-Aldrich, F7252-5G) was then loaded into one prepared capillary. Electroporation was performed using a NEPA21 Super Electroporator (Nepa Gene) connected to a negative electrode (CUY701P2E), consisting of a 60-mm Petri dish with a 4-mm-diameter platinum foil embedded in its center, and a handheld positive electrode (CUY701P2L) with a 4-mm-diameter flat platinum paddle. The negative electrode chamber was filled with 33 mL of HBSS, and embryos were submerged with their ventral side facing upwards. The injection capillary was carefully inserted through the ventral embryonic tissue, and approximately 0.2 µL of plasmid solution was delivered beneath the targeted tissue using an oil-driven microinjector.

For JZ-specific FGF signaling perturbation, dominant-negative FGFR1 (DN-FGFR1) plasmid solution was injected along the embryonic midline within the JZ, caudal to Hensen’s node, while avoiding the adjacent lateral NNE and anterior primary neural tube. For NNE-specific perturbation, the DN-FGFR1 plasmid solution was injected bilaterally into the NNE, carefully avoiding the medial JZ. In experiments combining NNE-specific FGF signaling perturbation with JZ cell tracking, the DN-FGFR1 plasmid was first injected into the bilateral NNE, followed by injection of the H2B-EBFP plasmid into the medial JZ using a separate microinjection capillary. To visually distinguish the injection solutions, the DN-FGFR1 plasmid was mixed with 0.05% Fast Green, whereas the H2B-EBFP plasmid was mixed with 0.05% phenol red (Sigma-Aldrich, P0290-100ML). DN-FGFR1 was a gift from Aixa Morales (Addgene plasmid #80431)^37^.

Following injection, embryos were electroporated using five square-wave pulses at 5.0 V, with a pulse duration of 50 ms and an interval of 200 ms. Electroporated embryos were subsequently transferred into 35-mm single-well dishes precoated with 1 mL of agar–quail albumen mixture and allowed to recover at room temperature for approximately 3 hours before further incubation at 37.5 °C in a humidified incubator until the desired developmental stages were reached.

### Whole-mount quail embryo immunofluorescent staining

Embryos were fixed with 4% paraformaldehyde (PFA, ProSciTech, C00432-1010) at RT for 30 mins and subsequently washed 3 times with phosphate-buffered saline (PBS) at RT, 5 mins each time. To increase the penetration of the antibodies, the fixed embryos were permeabilized in PBS containing 0.5% Triton X-100 (Sigma-Aldrich, T9284-500mL) at RT 3 times, 30 mins each time. The embryos were then blocked for 3 hours at RT. The blocking buffer was composed of 0.5 % Triton X-100, 0.02 % sodium dodecyl sulphate (SDS, Sigma-Aldrich, L4509-25G) and 1% bovine serum albumin (BSA, Sigma-Aldrich, A2153-50G) in PBS. After blocking, the embryos were submerged in primary antibodies diluted in dilution buffer (PBS containing 0.5% Triton X-100, 0.02 % SDS and 0.2 % BSA) overnight at 4°C, and the unbound antibodies were washed away with PBS containing 0.5 % Triton X-100 (0.5 % PBST) 6 times at RT, 10 mins each time. Primary antibodies used were: SOX2 (Abcam, AB97959, 1:200), Fibronectin (DSHB, B3/D6-s, 1:4), Fibronectin (Sigma Aldrich, F3648, 1:100), E-Cadherin (BD Biosciences, 610181, 1:100), p-Erk (Cell signaling, 9101s, 1:100), p-SMAD2 (Cell signaling, 3108S, 1:100), p-HH3 (ABclonal, AP0840, 1:1000). After primary antibody incubation, the embryos were then incubated with the corresponding secondary antibodies (Alexa Fluor™, Invitrogen) diluted in the dilution buffer (1:1000) overnight at 4°C and the unbound antibodies were washed away with PBST 6 times at RT, 10 mins each time. Depending on the purpose of the staining experiment, embryos could also be counterstained with DAPI (Sigma-Aldrich, MBD0015-15ML, 1:1000 diluted in 0.5 % PBST) for 15 mins at RT to visualize the nuclei and/or with phalloidin (Abcam, 1:1000 diluted in 0.5 % PBST) overnight at 4°C to visualize the F-actin. The embryos were then mounted with mounting media (Sigma-Aldrich, F4680-25ML) on a six-well glass bottom plate (Cellvis, P06-1.5H-N) for imaging or stored at 4°C in PBST for further usage.

### HCR Gold RNA-FISH

HCR Gold RNA-FISH reagents and the quail *FN1* (XM_015867978.3) probe were purchased from Molecular Instruments. RNA-FISH was performed according to the manufacturer’s online protocol (https://www.molecularinstruments.com/hcr-gold-rnafish). Briefly, embryos were pre-hybridised in 500 µL of pre-warmed HCR HiFi Probe Hybridisation Buffer at 37 °C for 30 mins, followed by overnight hybridisation at 37 °C in 500 µL of Hybridisation Buffer containing 10 µL of *FN1* probe, protected from light. Embryos were then washed four times for 15 mins each at 37 °C in 1× HCR HiFi Probe Wash Buffer, followed by incubation in 500 µL of HCR Gold Amplifier Buffer for 30 mins at room temperature (RT) with agitation. H1 and H2 hairpins (10 µL each for amplifiers X2 with label 546) were heated at 95 °C for 90 secs and allowed to cool to RT for 30 mins in the dark before being added to 500 µL of HCR Gold Amplifier Buffer. Embryos were incubated overnight in the amplification solution at RT with agitation in the dark, followed by four washes of 15 mins each in 500 µL of 1× HCR Gold Amplifier Wash Buffer at RT. Embryos were subsequently stained with DAPI for 15 mins, cleared sequentially in 30%, 60% and 90% glycerol, and mounted on a six-well glass bottom plate for imaging or stored at 4°C in PBST for further usage.

### FGF receptor, matrix metalloproteinase and TGF-β inhibitor treatments

The FGF receptor (FGFR) inhibitor infigratinib^32^ (also known as NVP-BGJ398; Focus Bioscience; 10 mM stock in DMSO), the broad-spectrum matrix metalloproteinase (MMP) inhibitor GM6001^50^ (Abcam, ab120845; 50 mM stock in DMSO) and the TGF-β receptor inhibitor SB431542^58^ (STEMCELL Technologies, 72232; 100 mM stock in DMSO) were diluted in HBSS at 1:1,000, 1:5,000 and 1:1,000, respectively, to achieve final concentrations of 10 µM, 10 µM and 100 µM. Corresponding DMSO controls were prepared at matched dilutions. For general inhibitor treatments, 20 µL of diluted inhibitor or DMSO control was applied on top and beneath cultured embryos at 1 ss. Embryos were allowed to develop to the desired stage, fixed in 4% PFA and stored at 4 °C for subsequent experiments.

For the static cell ingression assay following FGFR inhibition, embryos at 1 ss were treated with 20 µL of infigratinib or DMSO control as described above and maintained at RT for 3 hours. Embryos were subsequently electroporated with a plasmid encoding an H2B-tagged fluorescent protein to label cell nuclei using *ex ovo* electroporation. Following electroporation, infigratinib or DMSO control was reapplied, and embryos were returned to a humidified environmental chamber at 37.5 °C to develop to the desired stage. Embryos were then fixed for subsequent cell ingression analysis.

For simultaneous inhibition of FGF and TGF-β signaling, infigratinib (10 µM) and SB431542 (100 µM) were combined in HBSS and applied on top and beneath EC-cultured embryos at 1 ss. Embryos were divided into four treatment groups: DMSO control, infigratinib alone, SB431542 alone and combined infigratinib and SB431542 treatment. Embryos were allowed to develop until 7 ss, fixed in 4% PFA and stored at 4 °C for subsequent experiments.

### Confocal imaging of fixed embryos

Mounted embryos were imaged using a Zeiss LSM 710 confocal microscope equipped with an LD C-Apochromat 40×/1.1 numerical aperture (NA) long-working-distance objective. Images were acquired at a resolution of 1,024 × 1,024 pixels with a pixel dwell time of 3.15 µs. The z-stack depth was adjusted to encompass the entire region of interest (ROI). Fluorescence excited by the 488 nm and 561 nm laser lines was detected using GaAsP detectors, while the remaining fluorescence channels were imaged using the microscope’s built-in detectors.

For 2PE imaging, a tunable Mai Tai eHP DeepSee laser was used, with appropriate excitation wavelengths selected according to the fluorophores being imaged.

### Live imaging

For live imaging, EC-cultured quail embryos were transferred to six-well glass-bottomed plates with each well pre-coated with 250 µL of an agar–quail albumen mixture. Embryos were typically positioned with the dorsal surface facing the glass bottom. Embryos were imaged using a Zeiss LSM 710 confocal microscope equipped with a Plan Apochromat 20×/0.8 NA objective or an LD C-Apochromat 40×/1.1 NA long-working-distance objective for higher resolution. Images were acquired at a resolution of 512 × 512 pixels with a pixel dwell time of 3.15 µs. Fluorescence excited by the 488 nm and 561 nm laser lines was detected using GaAsP detectors, while the remaining fluorescence channels were imaged using the microscope’s built-in detectors. The imaging area and z-stack depth were adjusted according to the ROI, with acquisition intervals ranging from 5 to 10 min depending on the experimental requirements. Live imaging was performed at 37.5 °C, with the total imaging duration varying according to the experimental purpose, as specified in the Results. Only embryos exhibiting normal development during imaging were included in subsequent quantitative analyses.

### Quantification and statistical analysis

#### Quantification of JZ morphology and total cell numbers

To quantify JZ morphology, confocal image stacks were stitched using the Stitching function in ZEN Black software and converted to .ims format using Imaris File Converter for three-dimensional tissue reconstruction. The DAPI channel was manually segmented at every tenth optical section using the Surfaces function in Imaris, with SOX2 and E-cadherin fluorescence signals used to delineate the JZ boundaries from surrounding tissues. The manually defined contours were reconstructed to generate a single three-dimensional JZ surface for each embryo. The ML width, DV thickness and AP length of the JZ were extracted from the Surface Statistics panel in Imaris, yielding one measurement for each dimension per embryo. The resulting measurements were compared between developmental stages (5ss and 10ss) and between DMSO control and FGF inhibitor-treated embryos using GraphPad Prism.

To quantify total JZ cell numbers, the reconstructed JZ surface was used to mask the DAPI channel, restricting the fluorescence signal to the segmented JZ volume. DAPI-labelled nuclei within the masked volume were subsequently detected using the Spots function in Imaris. The total number of detected nuclei was extracted for each embryo and compared between developmental stages (5ss and 10ss) using GraphPad Prism.

#### Quantification of JZ cell morphology

To quantify JZ cell morphology, confocal image stacks of memb-EGFP-labelled cells were automatically segmented slice by slice using the cyto2 model in Cellpose 2^81,82^. The resulting binary segmentation masks were saved in .tif format and directly imported into Imaris, where individual cell surfaces were reconstructed in three dimensions using the Surfaces function. The height of each reconstructed cell was quantified as its extent along the z-axis, representing the DV cell length. The DV lengths of all reconstructed cells within each embryo were averaged to obtain a single mean value per embryo. The resulting embryo-level means were compared between 5ss and 10ss using GraphPad Prism.

#### H2B-based cell tracking and cell migration parameters quantification

Time-lapse confocal images were imported into Imaris for subsequent cell tracking and quantitative analysis. The sample drift was first corrected using the Reference Frame function. Individual nuclei labelled with an H2B-tagged fluorescent protein were then detected and tracked over time using the Spots function to reconstruct three-dimensional cell trajectories. To quantify cell ingression across the ML axis, the JZ was divided into 10% intervals based on relative distance from the midline. Z-axis cell displacements were averaged within each interval and plotted against their relative distance from the midline using GraphPad Prism. To compare cell ingression between experimental conditions, the JZ on either side of the midline was divided into three equal regions, with cells in the innermost and outermost thirds classified as medial and lateral, respectively^15^. Z-axis displacements of medial JZ cells were subsequently compared between experimental conditions using GraphPad Prism.

For directional analysis, the three-dimensional coordinates of individual cell trajectories were exported from Imaris and processed in MATLAB. Each trajectory was normalized to its initial position by subtracting the starting coordinates from all subsequent time points. The resulting trajectories were projected onto the XZ plane, and their orientations were grouped into 20° angular bins and visualised as polar histograms, with each bin weighted by the mean displacement of the corresponding trajectories.

#### Quantification of cell distribution in the late-stage junctional neural tube

To quantify the disruption of cell distribution in the junctional neural tube at later developmental stages (approximately 23 ss), the distances from individual H2B-labelled nuclei to the dorsal (D) and ventral (V) surfaces of the junctional neural tube were manually measured in Fiji using optical transverse sections from confocal images. The relative dorsoventral position of each cell was calculated as D/(D + V) × 100%, with 0% and 100% corresponding to the dorsal and ventral surfaces, respectively. Approximately ten transverse sections distributed along the anteroposterior axis of the junctional neural tube were analyzed per embryo. The resulting relative positions were grouped into 10% intervals and plotted as frequency histograms using GraphPad Prism.

#### Quantification of tissue deformation

Tissue deformation was analyzed using a velocity-field-based mesh-tracking approach^35,83^. Time-lapse confocal images were converted into two-dimensional surface projections using the Local Z Projector plugin in Fiji^84^. Tissue velocity fields were estimated using particle image velocimetry (PIVlab, MATLAB)^85^ with two interrogation passes (160 and 64 pixels) and corresponding step sizes of 64 and 32 pixels. Outlier velocity vectors were filtered using universal outlier detection^86^. The resulting velocity field was mapped onto MATLAB’s griddedInterpolant object (‘linear’ interpolation, ‘nearest’ extrapolation) to allow continuous evaluation. This field was then numerically integrated using MATLAB’s ode45 solver (relative and absolute tolerances of 10⁻⁶) to track the deformation of an initially regular quadrilateral mesh^35^. The projected area of each mesh element was calculated using the shoelace formula, whereas its mediolateral (ML) width was defined as the maximum extent along the x-axis. Mesh area and ML width were normalized to their initial values, and mean values were calculated from valid mesh elements at each time point.

#### Quantification of fibronectin protein, FN1 mRNA and p-ERK fluorescence intensity

To quantify fibronectin protein, *FN1* mRNA and p-ERK signals, confocal image stacks were first processed by maximum-intensity projection in Fiji. Three to four square regions of interest (ROIs; 20 × 20 µm) were then selected within the tissue region of interest in each projected image using the rectangle selection tool in Fiji. Fluorescence intensities of fibronectin, *FN1* or p-ERK were measured within each ROI and normalized to the corresponding DAPI fluorescence intensity. The normalized intensities from all ROIs within each embryo were averaged to obtain a single value per embryo. The resulting embryo-level mean intensities were compared between experimental conditions using GraphPad Prism.

#### Quantification of nuclear p-SMAD fluorescence intensity and percentage of pHH3 positive cells

To quantify nuclear p-SMAD2 fluorescence intensity, DAPI-labelled nuclei were identified using the Spots function in Imaris. The fluorescence intensities of p-SMAD2 and DAPI of each detected nucleus were extracted and exported for quantitative analysis. The p-SMAD2 intensity of each nucleus was normalized to its corresponding DAPI intensity. The normalized values from all nuclei within each embryo were averaged to obtain a single value per embryo. The resulting embryo-level mean intensities were compared between experimental conditions using GraphPad Prism.

To quantify the percentage of pHH3-positive cells, DAPI-labelled nuclei and pHH3-positive nuclei within the JZ were independently detected using the Spots function in Imaris. The numbers of total DAPI-labelled nuclei and pHH3-positive nuclei within the JZ were extracted for each embryo. The percentage of pHH3-positive cells was calculated as the number of pHH3-positive nuclei divided by the total number of DAPI-labelled nuclei × 100%. The resulting percentages were compared between developmental stages using GraphPad Prism.

#### Statistical analysis

Quantitative data are presented as mean ± s.e.m. and all statistical analyses were conducted with GraphPad Prism software (version 10.2.0). A two-tailed unpaired t-test was used when comparing two populations. A two-tailed paired t-test was used when comparing two sampling results taken from the same embryo. One-way ANOVA followed by Tukey’s multiple comparisons test was used for comparisons among three or more independent groups. Repeated-measures one-way ANOVA followed by Tukey’s multiple comparisons test was used for comparisons involving multiple measurements from the same biological sample. In a few cases, the Kolmogorov–Smirnov test was performed to compare the differences in data distribution between two populations. The details of the statistical analysis for specific experiments are described in the corresponding figure legends.

## RESOURCE AVAILABILITY

### Lead contact

Further information and requests for resources and reagents should be directed to and will be fulfilled by the Lead Contact, A/Prof. Melanie D. White

### Materials availability

Resources and reagents are available from the lead contact upon request.

### Data and code availability

The data are available from the lead contact upon reasonable request.

## ACKNOWLEDGMENTS

We acknowledge the IMB Advanced Microscopy Platform for access to specialized optical imaging instrumentation, associated computational analysis resources, and expert staff support. MDW was supported by a Future Fellowship (FT200100899) and a Discovery Project grant (DP220101878) from the Australian Research Council (ARC), and Ideas Grants (2013027, 2038843) from the National Health and Medical Research Council of Australia (NHMRC). We thank C.J. Weijer for helpful discussions on tracking tissue deformation.

## AUTHOR CONTRIBUTIONS

JXW; conceptualization, investigation, formal analysis, methodology, software, data curation, visualization, writing – original draft preparation, writing – review and editing. MP; investigation, formal analysis, methodology, software, data curation, writing – review and editing. SZT; methodology. AP; investigation. MV; supervision, writing – review and editing. MDW; conceptualization, data curation, formal analysis, funding acquisition, methodology, project administration, supervision, validation, visualization, writing – original draft preparation, writing – review and editing.

## DECLARATION OF INTERESTS

The authors declare no competing interests.

## Notes

### Competing Interest Statement

The authors have declared no competing interest.

## REFERENCES

1. Espina, J. A., Cordeiro, M. H. & Barriga, E. H. in Seminars in Cell & Developmental Biology. 12-23 (Elsevier).

2 Villeneuve, C. et al. Mechanical forces across compartments coordinate cell shape and fate transitions to generate tissue architecture. Nat Cell Biol 26, 207–218 (2024). 10.1038/s41556-023-01332-4

3 Xiong, F., Ma, W., Bénazéraf, B., Mahadevan, L. & Pourquié, O. Mechanical Coupling Coordinates the Co-elongation of Axial and Paraxial Tissues in Avian Embryos. Dev Cell 55, 354–366.e355 (2020). 10.1016/j.devcel.2020.08.007

4 Gill, H. K. et al. Hox gene activity directs physical forces to differentially shape chick small and large intestinal epithelia. Dev Cell 59, 2834–2849.e2839 (2024). 10.1016/j.devcel.2024.07.012

5 Weißenbruch, K., Alvizi, L., Burden, J. J. & Mayor, R. Reciprocal mechanochemical feedback couples neural crest migration and neurulation. bioRxiv, 2026.2008.2014.744800 (2026). 10.64898/2026.08.14.744800

6 Bellusci, S., Grindley, J., Emoto, H., Itoh, N. & Hogan, B. L. Fibroblast growth factor 10 (FGF10) and branching morphogenesis in the embryonic mouse lung. Development 124, 4867–4878 (1997). 10.1242/dev.124.23.4867

7 Greene, N. D. & Copp, A. J. Neural tube defects. Annu Rev Neurosci 37, 221–242 (2014). 10.1146/annurev-neuro-062012-170354

8 van der Spuy, M., Wang, J. X., Kociszewska, D. & White, M. D. The cellular dynamics of neural tube formation. Biochem Soc Trans 51, 343–352 (2023). 10.1042/BST20220871

9 Schoenwolf, G. C. On the morphogenesis of the early rudiments of the developing central nervous system. Scan Electron Microsc, 289–308 (1982).

10 Schoenwolf, G. C. Histological and ultrastructural studies of secondary neurulation in mouse embryos. Am J Anat 169, 361–376 (1984). 10.1002/aja.1001690402

11 Criley, B. B. Analysis of embryonic sources and mechanims of development of posterior levels of chick neural tubes. J Morphol 128, 465–501 (1969). 10.1002/jmor.1051280406

12 Schoenwolf, G. C. & Delongo, J. Ultrastructure of secondary neurulation in the chick embryo. Am J Anat 158, 43–63 (1980). 10.1002/aja.1001580106

13 Saitsu, H., Yamada, S., Uwabe, C., Ishibashi, M. & Shiota, K. Development of the posterior neural tube in human embryos. Anat Embryol (Berl) 209, 107–117 (2004). 10.1007/s00429-004-0421-2

14 Saitsu, H., Yamada, S., Uwabe, C., Ishibashi, M. & Shiota, K. Aberrant differentiation of the axially condensed tail bud mesenchyme in human embryos with lumbosacral myeloschisis. Anat Rec (Hoboken) 290, 251–258 (2007). 10.1002/ar.20426

15 Wang, J. X. et al. Quantitative live imaging reveals PRICKLE1 controls junctional neural tube morphogenesis independent of Planar Cell Polarity. Nat Commun 17 (2026). 10.1038/s41467-026-71242-0

16 Dady, A., Havis, E., Escriou, V., Catala, M. & Duband, J. L. Junctional neurulation: a unique developmental program shaping a discrete region of the spinal cord highly susceptible to neural tube defects. J Neurosci 34, 13208–13221 (2014). 10.1523/jneurosci.1850-14.2014

17 Eibach, S., Moes, G., Hou, Y. J., Zovickian, J. & Pang, D. Unjoined primary and secondary neural tubes: junctional neural tube defect, a new form of spinal dysraphism caused by disturbance of junctional neurulation. Childs Nerv Syst 33, 1633–1647 (2017). 10.1007/s00381-016-3288-7

18 Ali, M. & McNeely, P. D. Junctional neural tube defect: a supporting case report. Childs Nerv Syst 34, 1447–1448 (2018). 10.1007/s00381-018-3855-1

19 Florea, S. M., Faure, A., Brunel, H., Girard, N. & Scavarda, D. A case of junctional neural tube defect associated with a lipoma of the filum terminale: a new subtype of junctional neural tube defect? J Neurosurg Pediatr 21, 601–605 (2018). 10.3171/2018.1.Peds17492

20 Schmidt, C. et al. Junctional neural tube defect in a newborn: report of a fourth case. Childs Nerv Syst 33, 873–875 (2017). 10.1007/s00381-017-3353-x

21 Zhang, X. et al. Reciprocal epithelial-mesenchymal FGF signaling is required for cecal development. Development 133, 173–180 (2006). 10.1242/dev.02175

22 Ohuchi, H. et al. The mesenchymal factor, FGF10, initiates and maintains the outgrowth of the chick limb bud through interaction with FGF8, an apical ectodermal factor. Development 124, 2235–2244 (1997). 10.1242/dev.124.11.2235

23 Xu, X. et al. Fibroblast growth factor receptor 2 (FGFR2)-mediated reciprocal regulation loop between FGF8 and FGF10 is essential for limb induction. Development 125, 753–765 (1998). 10.1242/dev.125.4.753

24 Anderson, M. J., Schimmang, T. & Lewandoski, M. An FGF3-BMP Signaling Axis Regulates Caudal Neural Tube Closure, Neural Crest Specification and Anterior-Posterior Axis Extension. PLoS Genet 12, e1006018 (2016). 10.1371/journal.pgen.1006018

25 Deng, C. et al. Fibroblast growth factor receptor-1 (FGFR-1) is essential for normal neural tube and limb development. Dev Biol 185, 42–54 (1997). 10.1006/dbio.1997.8553

26 Maniou, E. et al. Caudal Fgfr1 disruption produces localised spinal mis-patterning and a terminal myelocystocele-like phenotype in mice. Development 150 (2023). 10.1242/dev.202139

27 Wallingford, J. B., Fraser, S. E. & Harland, R. M. Convergent extension: the molecular control of polarized cell movement during embryonic development. Dev Cell 2, 695–706 (2002). 10.1016/s1534-5807(02)00197-1

28 Shook, D. R. et al. Characterization of convergent thickening, a major convergence force producing morphogenic movement in amphibians. Elife 11 (2022). 10.7554/eLife.57642

29 Albu, M. et al. Distinct mechanisms regulate ventricular and atrial chamber wall formation. Nat Commun 15, 8159 (2024). 10.1038/s41467-024-52340-3

30 Hendzel, M. J. et al. Mitosis-specific phosphorylation of histone H3 initiates primarily within pericentromeric heterochromatin during G2 and spreads in an ordered fashion coincident with mitotic chromosome condensation. Chromosoma 106, 348–360 (1997). 10.1007/s004120050256

31 Serralbo, O. et al. Transgenesis and web resources in quail. Elife 9 (2020). 10.7554/eLife.56312

32 Guagnano, V. et al. Discovery of 3-(2,6-dichloro-3,5-dimethoxy-phenyl)-1-{6-[4-(4-ethyl-piperazin-1-yl)-phenylamino]-pyrimidin-4-yl}-1-methyl-urea (NVP-BGJ398), a potent and selective inhibitor of the fibroblast growth factor receptor family of receptor tyrosine kinase. J Med Chem 54, 7066–7083 (2011). 10.1021/jm2006222

33 Villedieu, A. et al. Live imaging and functional characterization of the avian hypoblast redefine the mechanisms of primitive streak induction. Nat Commun 16, 11616 (2025). 10.1038/s41467-025-66556-4

34 Caldarelli, P. et al. Self-organized tissue mechanics underlie embryonic regulation. Nature 633, 887–894 (2024). 10.1038/s41586-024-07934-8

35 Chuai, M., Serrano Nájera, G., Serra, M., Mahadevan, L. & Weijer, C. J. Reconstruction of distinct vertebrate gastrulation modes via modulation of key cell behaviors in the chick embryo. Sci Adv 9, eabn5429 (2023). 10.1126/sciadv.abn5429

36 Lunn, J. S., Fishwick, K. J., Halley, P. A. & Storey, K. G. A spatial and temporal map of FGF/Erk1/2 activity and response repertoires in the early chick embryo. Dev Biol 302, 536–552 (2007). 10.1016/j.ydbio.2006.10.014

37 Martinez-Morales, P. L. et al. FGF and retinoic acid activity gradients control the timing of neural crest cell emigration in the trunk. J Cell Biol 194, 489–503 (2011). 10.1083/jcb.201011077

38 Shimokita, E. & Takahashi, Y. Secondary neurulation: Fate-mapping and gene manipulation of the neural tube in tail bud. Dev Growth Differ 53, 401–410 (2011). 10.1111/j.1440-169X.2011.01260.x

39 Schwarzbauer, J. E. & DeSimone, D. W. Fibronectins, their fibrillogenesis, and in vivo functions. Cold Spring Harb Perspect Biol 3 (2011). 10.1101/cshperspect.a005041

40 Singh, P., Carraher, C. & Schwarzbauer, J. E. Assembly of fibronectin extracellular matrix. Annu Rev Cell Dev Biol 26, 397–419 (2010). 10.1146/annurev-cellbio-100109-104020

41 Sun, Y., Hamlin, A. J. & Schwarzbauer, J. E. Fibronectin matrix assembly at a glance. J Cell Sci 138 (2025). 10.1242/jcs.263834

42 Li, R., Herriges, J. C., Chen, L., Mecham, R. P. & Sun, X. FGF receptors control alveolar elastogenesis. Development 144, 4563–4572 (2017). 10.1242/dev.149443

43 Tsau, C. et al. Barx2 and Fgf10 regulate ocular glands branching morphogenesis by controlling extracellular matrix remodeling. Development 138, 3307–3317 (2011). 10.1242/dev.066241

44 Chen, Z. et al. FGF signaling activates a Sox9-Sox10 pathway for the formation and branching morphogenesis of mouse ocular glands. Development 141, 2691–2701 (2014). 10.1242/dev.108944

45 Sumbal, J. & Koledova, Z. FGF signaling in mammary gland fibroblasts regulates multiple fibroblast functions and mammary epithelial morphogenesis. Development 146 (2019). 10.1242/dev.185306

46 Sternlicht, M. D. & Werb, Z. How matrix metalloproteinases regulate cell behavior. Annu Rev Cell Dev Biol 17, 463–516 (2001). 10.1146/annurev.cellbio.17.1.463

47 McLaren, S. B. P. et al. Differential tissue deformability underlies fluid pressure-driven shape divergence of the avian embryonic brain and spinal cord. Dev Cell 60, 2237–2247.e2234 (2025). 10.1016/j.devcel.2025.04.010

48 Linask, K. K., Han, M., Cai, D. H., Brauer, P. R. & Maisastry, S. M. Cardiac morphogenesis: matrix metalloproteinase coordination of cellular mechanisms underlying heart tube formation and directionality of looping. Dev Dyn 233, 739–753 (2005). 10.1002/dvdy.20377

49 Balasubramaniam, L. et al. Tissue spreading reorganises the extracellular matrix to establish the pre-gastrulation avian blastoderm architecture. bioRxiv, 2025.2004.2006.647388 (2026). 10.1101/2025.04.06.647388

50 Santiskulvong, C. & Rozengurt, E. Galardin (GM 6001), a broad-spectrum matrix metalloproteinase inhibitor, blocks bombesin- and LPA-induced EGF receptor transactivation and DNA synthesis in rat-1 cells. Exp Cell Res 290, 437–446 (2003). 10.1016/s0014-4827(03)00355-0

51 de Almeida, P. G., Pinheiro, G. G., Nunes, A. M., Gonçalves, A. B. & Thorsteinsdóttir, S. Fibronectin assembly during early embryo development: A versatile communication system between cells and tissues. Dev Dyn 245, 520–535 (2016). 10.1002/dvdy.24391

52 Huss, D. J. et al. Avian Primordial Germ Cells Contribute to and Interact With the Extracellular Matrix During Early Migration. Front Cell Dev Biol 7, 35 (2019). 10.3389/fcell.2019.00035

53 Ignotz, R. A. & Massagué, J. Transforming growth factor-beta stimulates the expression of fibronectin and collagen and their incorporation into the extracellular matrix. J Biol Chem 261, 4337–4345 (1986).

54 Leonard, C. M. et al. Role of transforming growth factor-beta in chondrogenic pattern formation in the embryonic limb: stimulation of mesenchymal condensation and fibronectin gene expression by exogenenous TGF-beta and evidence for endogenous TGF-beta-like activity. Dev Biol 145, 99–109 (1991). 10.1016/0012-1606(91)90216-p

55 Cushing, M. C., Mariner, P. D., Liao, J. T., Sims, E. A. & Anseth, K. S. Fibroblast growth factor represses Smad-mediated myofibroblast activation in aortic valvular interstitial cells. Faseb j 22, 1769–1777 (2008). 10.1096/fj.07-087627

56 Chen, P. Y. et al. FGF regulates TGF-β signaling and endothelial-to-mesenchymal transition via control of let-7 miRNA expression. Cell Rep 2, 1684–1696 (2012). 10.1016/j.celrep.2012.10.021

57 Flokis, M. & Lovicu, F. J. FGF-2 Differentially Regulates Lens Epithelial Cell Behaviour during TGF-β-Induced EMT. Cells 12 (2023). 10.3390/cells12060827

58 Inman, G. J. et al. SB-431542 is a potent and specific inhibitor of transforming growth factor-beta superfamily type I activin receptor-like kinase (ALK) receptors ALK4, ALK5, and ALK7. Mol Pharmacol 62, 65–74 (2002). 10.1124/mol.62.1.65

59 Shi, Y. & Massagué, J. Mechanisms of TGF-beta signaling from cell membrane to the nucleus. Cell 113, 685–700 (2003). 10.1016/s0092-8674(03)00432-x

60 Massagué, J. TGFβ signalling in context. Nat Rev Mol Cell Biol 13, 616–630 (2012). 10.1038/nrm3434

61 Nikolopoulou, E., Galea, G. L., Rolo, A., Greene, N. D. & Copp, A. J. Neural tube closure: cellular, molecular and biomechanical mechanisms. Development 144, 552–566 (2017). 10.1242/dev.145904

62 Kautto, E. A. et al. Expanding the clinical phenotype of FGFR1 internal tandem duplication. Cold Spring Harb Mol Case Stud 8 (2022). 10.1101/mcs.a006174

63 Goel, H., Yachmenikova, V., McKenny, T., Klucknow, H. & O’Donnell, S. FGFR1 Tyrosine Kinase Domain Variant p.Val561Met in Caudal Dysraphism: A Case Report. Birth Defects Res 117, e70000 (2025). 10.1002/bdr2.70000

64 Vong, K. I. et al. Risk of meningomyelocele mediated by the common 22q11.2 deletion. Science 384, 584–590 (2024). 10.1126/science.adl1624

65 Moury, J. D. & Schoenwolf, G. C. Cooperative model of epithelial shaping and bending during avian neurulation: autonomous movements of the neural plate, autonomous movements of the epidermis, and interactions in the neural plate/epidermis transition zone. Dev Dyn 204, 323–337 (1995). 10.1002/aja.1002040310

66 Nikolopoulou, E. et al. Spinal neural tube closure depends on regulation of surface ectoderm identity and biomechanics by Grhl2. Nat Commun 10, 2487 (2019). 10.1038/s41467-019-10164-6

67 Morita, H. et al. Cell movements of the deep layer of non-neural ectoderm underlie complete neural tube closure in Xenopus. Development 139, 1417–1426 (2012). 10.1242/dev.073239

68 Christodoulou, N. & Skourides, P. A. Distinct spatiotemporal contribution of morphogenetic events and mechanical tissue coupling during Xenopus neural tube closure. Development 149 (2022). 10.1242/dev.200358

69 Ybot-Gonzalez, P. et al. Neural plate morphogenesis during mouse neurulation is regulated by antagonism of Bmp signalling. Development 134, 3203–3211 (2007). 10.1242/dev.008177

70 Castranio, T. & Mishina, Y. Bmp2 is required for cephalic neural tube closure in the mouse. Dev Dyn 238, 110–122 (2009). 10.1002/dvdy.21829

71 Rozario, T. & DeSimone, D. W. The extracellular matrix in development and morphogenesis: a dynamic view. Dev Biol 341, 126–140 (2010). 10.1016/j.ydbio.2009.10.026

72 Guillon, E. et al. Fibronectin is a smart adhesive that both influences and responds to the mechanics of early spinal column development. Elife 9 (2020). 10.7554/eLife.48964

73 Sakai, T., Larsen, M. & Yamada, K. M. Fibronectin requirement in branching morphogenesis. Nature 423, 876–881 (2003). 10.1038/nature01712

74 Spurlin, J. W. et al. Mesenchymal proteases and tissue fluidity remodel the extracellular matrix during airway epithelial branching in the embryonic avian lung. Development 146 (2019). 10.1242/dev.175257

75 Araya, C., Carmona-Fontaine, C. & Clarke, J. D. Extracellular matrix couples the convergence movements of mesoderm and neural plate during the early stages of neurulation. Dev Dyn 245, 580–589 (2016). 10.1002/dvdy.24401

76 Zhu, M. et al. A fibronectin gradient remodels mixed-phase mesoderm. Sci Adv 10, eadl6366 (2024). 10.1126/sciadv.adl6366

77 Mertens, A. et al. Laminin alpha5 and integrins alpha3 and alpha6 coordinately regulate collective cell migration in vivo. Development 153 (2026). 10.1242/dev.205312

78 Gonzalez-Gobartt, E. et al. Cell intercalation driven by SMAD3 underlies secondary neural tube formation. Dev Cell 56, 1147–1163 e1146 (2021). 10.1016/j.devcel.2021.03.023

79 Ainsworth, S. J., Stanley, R. L. & Evans, D. J. Developmental stages of the Japanese quail. J Anat 216, 3–15 (2010). 10.1111/j.1469-7580.2009.01173.x

80 Hamburger, V. & Hamilton, H. L. A series of normal stages in the development of the chick embryo. J Morphol 88, 49–92 (1951).

81 Stringer, C., Wang, T., Michaelos, M. & Pachitariu, M. Cellpose: a generalist algorithm for cellular segmentation. Nat Methods 18, 100–106 (2021). 10.1038/s41592-020-01018-x

82 Pachitariu, M. & Stringer, C. Cellpose 2.0: how to train your own model. Nat Methods 19, 1634–1641 (2022). 10.1038/s41592-022-01663-4

83 Serra, M., Streichan, S., Chuai, M., Weijer, C. J. & Mahadevan, L. Dynamic morphoskeletons in development. Proc Natl Acad Sci U S A 117, 11444–11449 (2020). 10.1073/pnas.1908803117

84 Herbert, S. et al. LocalZProjector and DeProj: a toolbox for local 2D projection and accurate morphometrics of large 3D microscopy images. BMC Biol 19, 136 (2021). 10.1186/s12915-021-01037-w

85 Thielicke, W. & Sonntag, R. Particle Image Velocimetry for MATLAB: Accuracy and enhanced algorithms in PIVlab. Journal of Open Research Software 9, 12–12 (2021).

86 Westerweel, J. & Scarano, F. Universal outlier detection for PIV data. Experiments in fluids 39, 1096–1100 (2005).

